# SPP1 mediates cisplatin resistance in Basal/Squamous urothelial cancer cells via alphaV-integrin

**DOI:** 10.64898/2026.11.30.768814

**Authors:** Aymeric Zadoroznyj, Zorana Boric, Carl-Adam Mattsson, Viktor Sincic, Carina Bernardo, Lena Tran, Kristina Lundberg, Pontus Eriksson, Fredrik Liedberg, Gottfrid Sjödahl

## Abstract

For decades, cisplatin-based chemotherapy has been the first-line systemic treatment for urothelial cancer (UC) and it remains an important treatment option. However, the survival benefit is modest, and no predictive biomarkers are in clinical use. Recently, intratumoral SPP1 (osteopontin) expression has been linked to therapy resistance in urothelial and other solid cancers.

Single-cell RNA-seq and immunofluorescence were used to evaluate SPP1 expression in subsets of intratumoral macrophages and urothelial cancer cells. Both SPP1 positive cell types were associated with treatment resistance (p< 0.007) in a molecular subtype dependent manner. Genes co-expressed with *SPP1* in cancer cells of the Basal/Squamous subtype included canonical targets of NRF2 and its associated UC-specific metabolic signature. Functional studies in cell lines and patient-derived organoids demonstrated that exogenous or overexpressed SPP1 protein promotes cisplatin resistance. Similarly, co-culture with SPP1-expressing macrophages or their conditioned media also led to reduced cell death, which was abrogated by SPP1 knockdown in macrophages. Mechanistically, SPP1-induced resistance was independent of CD44 but required binding to αV-integrin which induced FAK phosphorylation. RNA-seq of SPP1-altered, cisplatin treated, cell lines showed that high SPP1 levels inhibit or even broadly reverse the global transcriptional response to cisplatin in Basal/Squamous urothelial cancer cells.

These results suggest that SPP1 protein secreted by subsets of either M2-like macrophages or Basal/Squamous cancer cells adapted to oxidative/metabolic stress, binds to αV-integrins protecting the tumor from cisplatin-induced cytotoxicity. Combined SPP1 expression analysis and molecular subtyping on diagnostic tissue samples may prove useful to identify urothelial cancer patients that derive no benefit from systemic chemotherapy.

## Introduction

Around 50% of patients with muscle-invasive urothelial cancer (UC) treated with radical cystectomy are cured by surgery alone [Kollberg et al., 2019]. Patients who are not cured by cystectomy eventually experience local and/or metastatic relapse after which expected survival is limited [Hautmann et al., 2012]. Addition of cisplatin-based neoadjuvant chemotherapy (NAC) adds an absolute survival benefit of 5-8% compared to radical cystectomy alone [Vale et al., 2005; Yin et al., 2016], which is ascribed to the eradication of chemotherapy-sensitive micrometastatic disease. The current best measure of NAC sensitivity is the pathologic response. However, this information is only available after surgery and cannot guide neoadjuvant therapy selection. The recent European Medical Agency approval of peri-operative systemic treatment combinations i.e. cisplatin-gemcitabine-durvalumab [Powles et al., 2024] and the new first-line peri-operative regimen enfortumab vedotin-pembrolizumab [Vulsteke et al., 2026; Galsky et al., 2026] further increases the need for pre-operative biomarkers stratifying patients according to their likelihood of response. Such a stratification could reduce the application of toxic systemic therapies while maintaining their beneficial effects, improving the net therapeutic benefit.

Exploratory findings have suggested that high SPP1 (osteopontin) expression in pretreatment tumor biopsies is associated with a lack of response to NAC whereas low SPP1 expression appears to be associated with a greater likelihood of complete pathologic response [Sjödahl et al., 2022]. Furthermore, this association appeared to be driven by specific molecular subtypes, particularly Basal/Squamous (Ba/Sq) tumors, whereas the more prevalent Urothelial-like (Uro) subtype showed no association with response. SPP1 is a secreted matrix-associated protein that is normally expressed in bone and kidney tissue, as well as in a broader range of tissues in response to injury [Rittling et al., 1999], but is present at very low levels in normal bladder tissue. Initially identified as an overexpressed protein in a rat osteosarcoma cell line [Oldberg et al., 1986], SPP1 has subsequently been found to be highly expressed in cell lines and tumor tissues across a wide range of cancer types [Dong et al., 2026]. Recently, single-cell RNA sequencing (scRNA-seq) studies have identified subsets of adverse SPP1+ M2-like tumor-associated macrophages (TAMs) in solid tumors. These SPP1+ TAMs are highly immune-suppressive, pro-fibrotic, and associate with poor outcomes and therapy resistance [Fabre et al., 2023; Bill et al., 2023], including in bladder cancer [Chen et al., 2025; Tran et al., 2026]. In UC, SPP1+ TAMs are enriched in tumors that persist after chemotherapy treatment [Carvalho et al., 2026; Leypold et al., 2025], strengthening the link between SPP1 expression and chemoresistance in UC. Extracellular SPP1 protein interacts with cells through a C-terminal CD44 binding domain or through a central integrin binding arginine-glycine-aspartate (RGD) motif [Lund et al., 2009]. The binding of SPP1 to either CD44 or integrins on the surface of various cell types has recently begun to unravel causal roles in immune dysfunction and therapy resistance in many cancer types [Fabre et al., 2023; Bill et al., 2023; Chen et al., 2025; Tran et al., 2026; Henriques et al., 2025; Klement et al., 2018].

In this work, we employ complementary approaches to investigate the role of SPP1 in the chemoresistance of UC. In addition to the previously described SPP1-expressing tumor-associated macrophages (TAMs) [Tran et al., 2026; Carvalho et al., 2026], we identify a subpopulation of Ba/Sq cancer cells that express SPP1 and exhibit altered oxidative stress-related metabolic programs. Furthermore, we establish that SPP1 is directly involved in chemoresistance in vitro, an effect seen in Ba/Sq but not in Uro subtypes, which requires αV-integrin binding, but is not dependent on the source of SPP1 (cancer cell-derived, macrophage-derived or recombinant protein). Finally, by exposing Ba/Sq cells to cisplatin, we show that overexpressed or exogenously added SPP1 protein reverses a broad transcriptional response to short-term treatment.

These findings identify a direct SPP1-mediated resistance mechanism that can potentially be targeted to improve responses to cisplatin-containing combination treatments. SPP1 expression combined with molecular subtyping may be informative for pre-operative systemic therapy selection.

## Material and methods

### Patient Cohort and Lund Taxonomy Classification

Expression of SPP1 and its association with treatment response were investigated in the ‘Lund’ Chemo Cohort, a publicly available microarray dataset (GSE169455 [Sjödahl *et al*., 2022]) including 149 patients with muscle-invasive UC. Among these patients, 125 received NAC and 24 received induction chemotherapy (i.e. pre-operative systemic cisplatin-based combination chemotherapy and subsequent radical cystectomy among those individuals responding [Liedberg *et al*., 2015]). Transcriptomic molecular subtype classification of this cohort was updated using the latest version of the Lund Taxonomy (LundTax) classifier [Cotillas *et al*., 2024], available through the LundTaxR package (https://github.com/LundBladderCancerGroup/LundTaxR). Tumors were classified into the five main molecular subtypes: Urothelial-like (Uro), Genomically Unstable (GU), Basal/Squamous (Ba/Sq), Mesenchymal-like (Mes), and Small-cell/Neuroendocrine-like (Sc/Ne).

### Single-cell RNA sequencing analyses

The SPP1 expression across cell types was assessed using in-house single-cell RNA-sequencing (scRNA-seq) data generated with the 10x Genomics Chromium Single Cell 3′ Gene Expression platform using v3.1 chemistry (10x Genomics, Pleasanton, CA, USA), according to the manufacturer’s protocol. Tumor tissue obtained during transurethral resection was dissociated using Liberase DH Research Grade (Roche, Basel, Switzerland) followed by ACCUMAX (Innovative Cell Technologies, San Diego, CA, USA) using the gentleMACS Octo Dissociator system (Miltenyi Biotec, Bergisch Gladbach, Germany). Cell suspensions underwent red blood cell lysis using Red Blood Cell Lysis Solution (Miltenyi Biotec), followed by washing and filtration. Cell concentration and viability were assessed before cryopreservation of cell suspensions in 90% fetal bovine serum (FBS) and 10% dimethyl sulfoxide (DMSO). Following thawing, dead cells were depleted using the Dead Cell Removal Kit (Miltenyi Biotec) prior to scRNA-seq library preparation. Sequencing data were processed using Cell Ranger v6.1.2 (10x Genomics) for primary processing and generation of gene-cell count matrices. Quality control and initial downstream processing were performed using Seurat v4.3.0 [Hao et al., 2021] and popsicleR v0.2.1 [Grandi *et al*., 2022]. Per-sample quality-control thresholds were defined based on standard scRNA-seq quality metrics, including mitochondrial transcript fraction, number of detected genes, and UMI count. Subsequently, DropletQC [Muskovic and Powell, 2021] was applied to identify empty droplets and droplets containing damaged or partially lysed cells, with filtering performed separately within annotated cell types to account for cell-type-specific distributions of RNA content and nuclear fraction.

### Multiplex immunofluorescence staining

Staining was performed on tissue microarrays (TMA) from the ‘Lund’ Chemo cohort including two 1.0 mm tissue cores per tumor, covering tumor-rich areas from the same formalin-fixed paraffin embedded tissue block that was used for RNA extraction. Cellular localization of SPP1 was assessed by multiplex immunofluorescence with the Opal™ system from Akoya Biosciences (Marlborough, MA, USA). The staining panel was composed of CD68 (macrophages), CD34 (endothelial cell), pan-cytokeratin (Pan-CK, epithelial cells) and SPP1. Antibodies, dilutions and corresponding Opal are specified in Table S1. Immunostaining procedures were performed on a Discovery Ultra automated staining instrument (Ventana Medical Systems Inc, Tucson, AZ, USA) followed by spectral DAPI counterstaining (Akoya Biosciences). Multiplex immunofluorescence images were scanned using the PhenoImager HT system (Akoya Biosciences) with optimized exposure for each fluorophore. Spectral unmixing was done using a custom library, generated with inForm software (Akoya Biosciences). Library slides included Pan-CK for each fluorophore, DAPI-only, and an unstained slide for autofluorescence detection.

### Multiplex immunofluorescence data analyses

Unmixed images were imported into QuPath (v. 0.6.1) [Bankhead et al., 2017] for image analysis. Cores with missing tissues, staining artefacts, or fewer than 1000 cancer cells were excluded from further analysis. Cell and nuclear segmentation was performed using InstanSeg [Goldsborough et al., 2024] based on DAPI, CD68, Pan-CK and CD34 signals, with a tile size of 512 px and a padding of 32 px. Positivity thresholds were established for each channel and combined into a composite cell-type classifier. Macrophages present within tumor nests occasionally appeared Pan-CK positive due to signal from surrounding cancer cells. Manual review identified no cases with CD68+ cancer cells, and all CD68^+^ cells were therefore classified as macrophages regardless of Pan-CK status. The percentage of SPP1^+^ macrophages and cancer cells were calculated for each tumor and also combined into a composite score. To that end, macrophages and cancer cells were scored from 0 to 5 according to their respective percentages (0%-1%, 1-2%, 2-5%, 5-10%, 10-20% and >20% for macrophages, and 0-0,5%, 0.5-1%, 1-2,5%, 2.5-5%, 5-10%, and >10% for cancer cells).

### Immunohistochemistry

CD44 immunohistochemistry was performed on the ‘Lund’ Chemo TMA cohort. Sections were stained with a primary antibody against CD44 on the Discovery Ultra automated staining instrument (Ventana Medical) using DAB detection reagent, scanned using a NanoZoomer S60 (Hamamatsu Photonics, Hamamatsu City, Japan), and evaluated as digital images with PathXL Tutor software (Cirdan Imaging Limited, Lisburn, UK). Staining was assessed based on a combination of intensity of labelling (score 0-3) and the percentage of positive cancer cells (0-10%, 10-20%, 20-50%, 50-80% and 80-100%). For each patient, the mean value from two TMA cores was used in the analyses.

### Cell line subtype identification

To identify cell lines representative of the molecular subtypes defined by the Lund taxonomy, transcriptomic data from human bladder cancer cell lines were retrieved from publicly available resources. These included the microarray datasets GSE5845 [Lee et al., 2007] and GSE64279 [Earl et al., 2015], and RNA-seq data from the DepMap project (Broad Institute, release 24Q2). Commercially available cell lines were classified using the LundTax algorithm as described above and lines with the highest classification score per subtype were selected.

### Cell lines, organoid culture and treatments

UC cell lines SW780 and RT4 classified as Uro subtype, and SCaBER and VMCUB1 classified as Ba/Sq were cultured in DMEM (HyClone, Cytiva, Logan, UT, USA) supplemented with 10% Fetal Bovine Serum (FBS) (Gibco, Thermo Fisher Scientific, Waltham, MA, USA) and 1% penicillin-streptomycin (Gibco), at 37 °C, and in a 5% CO_2_ environment. Cells derived from a Ba/Sq patient-derived xenograft model (BaSq.2) [Bernardo et al., 2025] were initially cultured in 2D in DMEM supplemented with 5% FBS, 1% HEPES (HyClone), 5 µg/mL recombinant human insulin (Gibco), and 20 ng/mL recombinant human EGF (STEMCELL Technologies, Vancouver, Canada). After two passages, the cells were embedded in Matrigel (Corning, NY, USA) at a density of 5,000 cells per 20 µL Matrigel drop and incubated for 30 min at 37°C in a 5% CO₂ environment. Subsequently, DMEM/F12 medium (HyClone) supplemented with OncoPro™ Tumoroid Culture Medium Kit (Gibco) and 1% penicillin-streptomycin was added. The medium was changed three times a week, and the organoids were split every 14 days. Cell lines and organoids were pretreated for 1 h or 24 h, respectively, with 1 µg/mL recombinant human SPP1 (R&D systems, Minneapolis, USA), 10 µg/mL blocking antibody against CD44 (Thermofisher Scientific, Waltham, USA), 10 µg/mL rat IgG control (Thermofisher Scientific, Waltham, USA), 100 µM RGD peptide (Sigma-Aldrich, St. Louis, MO, USA) and/or 100 µM RGES (Sigma-Aldrich), followed by cisplatin (Sigma-Aldrich) treatment for 48 h at concentrations ranging from 1 to 50 µM. Cell viability in 2D culture was assessed using the Cell Proliferation Kit I (MTT) (Roche, Basel, Switzerland), whereas organoid viability was evaluated using the CellTiter-Glo® 3D Cell Viability Assay (Promega, Madison, WI, USA).

### Macrophage culture and co-culture experiment

Peripheral blood mononuclear cells (PBMCs) were isolated from peripheral blood, obtained from Skåne University Hospital in Lund, by Ficoll density-gradient centrifugation. Residual red blood cells were removed using Red Blood Cell Lysis Solution (Miltenyi Biotec). Monocytes were then positively isolated through MACS® separation using CD14+ beads (Miltenyi Biotec). Purified monocytes were resuspended in RPMI medium (HyClone) containing 10% FBS and 100 ng/mL M-CSF (PeproTech/Thermo Fisher Scientific, Rocky Hill, NJ, USA) or GM-CSF (PeproTech) and seeded at a density of 10^6^ cells per well in a 6-well plate. Following five days of differentiation, macrophages were polarized with 10 ng/mL of IL-10 (PeproTech) or 10 ng/mL of IFN-γ (PeproTech) for 48 h. Macrophage-conditioned media, either before or after activation, was collected, filtered with a 0.2 µm filter, diluted to 50% with DMEM medium, and used to pretreat the SCaBER and RT4 cell lines for 24 h before 48 h of cisplatin exposure. Co-culture experiments between the SCaBER cell line and macrophages from different donors were performed in 24-well Transwell plates (Corning, NY, USA) and treated with cisplatin for 48 h.

### Gene modulation

Stable overexpression of human SPP1 in SCaBER and RT4 cell lines was established through lentiviral transduction with Lenti ORF particles SPP1-Myc-DDK-Puro (OriGene Technologies, Rockville, MD, USA) or Lenti ORF control particles Myc-DDK-Puro (OriGene Technologies). Viral infections were performed at a MOI (multiplicity of infection) of 5 and with 8 µg/mL of polybrene followed by selection with 1 µg/mL of puromycin added to the culture medium (InvivoGen, San Diego, CA, USA). Gene knockdown experiments were carried out using siRNAs targeting SPP1 (GeneGlobe ID: SI03055409, Qiagen), ITGAV (GeneGlobe ID: SI100034342, Qiagen), CD44 (GeneGlobe ID: SI103098123, Qiagen), or with a non-targeting control siRNA (1027281, Qiagen) delivered with Lipofectamine RNAiMAX (Invitrogen, Carlsbad, CA, USA) according to the manufacturer’s protocol.

### RNA extraction and RT-qPCR

Total RNA was extracted from macrophages and cancer cell lines using the QIAshredder (Qiagen, Hilden, Germany) and the RNEasy mini kit (Qiagen, Hilden, Germany), following the manufacturer’s protocol, with the QIAcube connect instrument (Qiagen). Reverse transcription was then performed using the iScript™ cDNA synthesis kit (Bio-Rad Laboratories, Hercules, CA, USA). RT-qPCR was carried out on a QuantStudio™ 7 Flex Real-Time PCR System (Applied Biosystems/Thermo Fisher Scientific, Waltham, MA, USA) using TaqMan™ Fast Advanced Master Mix (Applied Biosystems) and primers for *SPP1* (Hs00959010_m1, Thermofisher Scientific), *CD44* (Hs01075864_m1, Thermofisher Scientific), *ITGAV* (Hs00233808_m1, Thermofisher Scientific) and *UBC* (Hs05002522_g1, Thermofisher Scientific). Relative expression levels were calculated using the ΔCt or 2^-ΔΔCt method and normalized to *UBC* expression. Data analysis was done with the QuantStudio™ Real-Time PCR Software (Thermofisher Scientific).

### RNA sequencing

Following SPP1 modulation or treatment with SPP1 protein, SCaBER and VMCUB1 cell lines were exposed to cisplatin at 5 µM for 24 h. Each experimental condition was performed in triplicate. Total RNA was then extracted simultaneously from all samples as previously described and subjected to RNA sequencing. Sequencing and data processing was performed according to a previously described pipeline [Eriksson et al., 2026], with GeTMM as output. Differential expression analysis was performed using the R package ‘limma’. The final expression matrix used for analyses and the raw data are available through Zenodo (10.5281/zenodo.24565197) and the NCBI Sequence Read Archive (SRA, http://www.ncbi.nlm.nih.gov/bioproject/1568834).

### Protein extraction and western blots

Cells were washed three times with 1X DPBS (HyClone) and lysed in 1X RIPA buffer (Thermofisher Scientific) supplemented with cOmplete™ Protease Inhibitor Cocktail (Roche) and PhosSTOP™phosphatase inhibitor cocktail (Roche). Protein concentration was determined using the Precision Red Advanced Protein Assay (Cytoskeleton, Inc., Denver, CO, USA). Protein samples were prepared with 4x Laemmli Sample Buffer (Bio-Rad Laboratories) supplemented with dithiothreitol (DTT) (Bio-Rad Laboratories) and denatured 5 min at 95°C prior to electrophoresis. Proteins were separated by SDS-PAGE on Mini-PROTEAN® TGX™ Precast Protein Gels (Bio-Rad Laboratories) and transferred onto Nitrocellulose membranes using Trans-Blot Turbo Transfer System (Bio-Rad Laboratories) and Trans-Blot Turbo mini 0,2 μm Nitrocellulose Transfer Packs (Bio-Rad Laboratories). Membranes were probed with primary antibodies for: CD44 (156-3C11, Cell Signaling Technology, Danvers, MA, USA), ITGAV (EPR16800, Abcam, Cambridge, UK), β-Actin-HRP (13E5, Cell Signaling Technology), Focal Adhesion Kinase (FAK) (EP695Y, Abcam, Cambridge, UK), and phospho-FAK (EP2160Y, Abcam, Cambridge, UK) and incubated overnight at 4°C. After washing, membranes were incubated for 30 min with HRP-conjugated anti-rabbit (Thermofisher Scientific) or anti-mouse (Thermofisher Scientific) secondary antibodies. Detection was performed using the ChemiDoc™ MP imaging system (Bio-Rad Laboratories) with Clarity ECL Western Blotting Substrates (Bio-Rad Laboratories).

### Cytokine arrays

Macrophage cytokine secretion was analyzed using the Human Cytokine Antibody Array (Membrane, 80 Targets) (Abcam), according to the manufacturer’s protocol. Conditioned media were collected 48 h after transfection of macrophages with control siRNA or siRNA targeting SPP1. The blot was imaged using ChemiDoc™ MP imaging system. Spots intensities were quantified using ImageJ software and normalized to the positive control spot on each membrane.

### ELISA

Quantification of human SPP1 concentration in media from bladder cancer cell lines and macrophages was performed using Human Osteopontin/SPP1 ELISA Kit (Invitrogen), according to the manufacturer protocol. SPP1 concentrations were calculated from a standard curve generated using the supplied standards.

### Statistical analyses

All statistical analyses and visualizations were performed using the R software (v4.3.2) or the GraphPad Prism software (v10.4.1). Normality tests and two-sided non-parametric tests with a significance threshold of 0.05 were used for multiplex and IHC analysis. Normality test and multiple paired t test with a significance threshold of 0.05 were used for viability analysis. Two sample t-tests were used to test RNA expression levels between groups.

## Results

### High SPP1 RNA-expression is associated with cisplatin-based chemotherapy resistance in non-Uro subtypes

To describe the role of *SPP1* expression in treatment resistance of urothelial cancer (UC), we re-analyzed a cohort consisting of 149 patients (‘Lund’ Chemo cohort) treated with cisplatin-based neoadjuvant chemotherapy (NAC). Tumors were classified using the recently updated LundTax molecular subtype algorithm and grouped into Urothelial-like (Uro) and other (non-Uro) subtypes. Expression of *SPP1* was higher in the non-Uro subtypes (p=0.00041) (Figure 1A). Moreover, when each group was divided according to pathological response in the radical cystectomy specimen, high *SPP1* expression was strongly associated with treatment resistance in the non-Uro subtypes (p=9.3e-6) whereas no such association was observed in the Uro subtype (p = 0.82) (Figure 1B). We then used in-house bulk RNA-seq data [Eriksson et al., 2026] to test if different splice variants were expressed in the subtypes. *SPP1-a* was the dominant isoform with lower proportions of *SPP1-b* and *SPP1-c*. Identical distributions were obtained in all UC molecular subtypes, suggesting that differences in response were not due to shifts in isoform expression (Figure S1).

**Figure 1.**
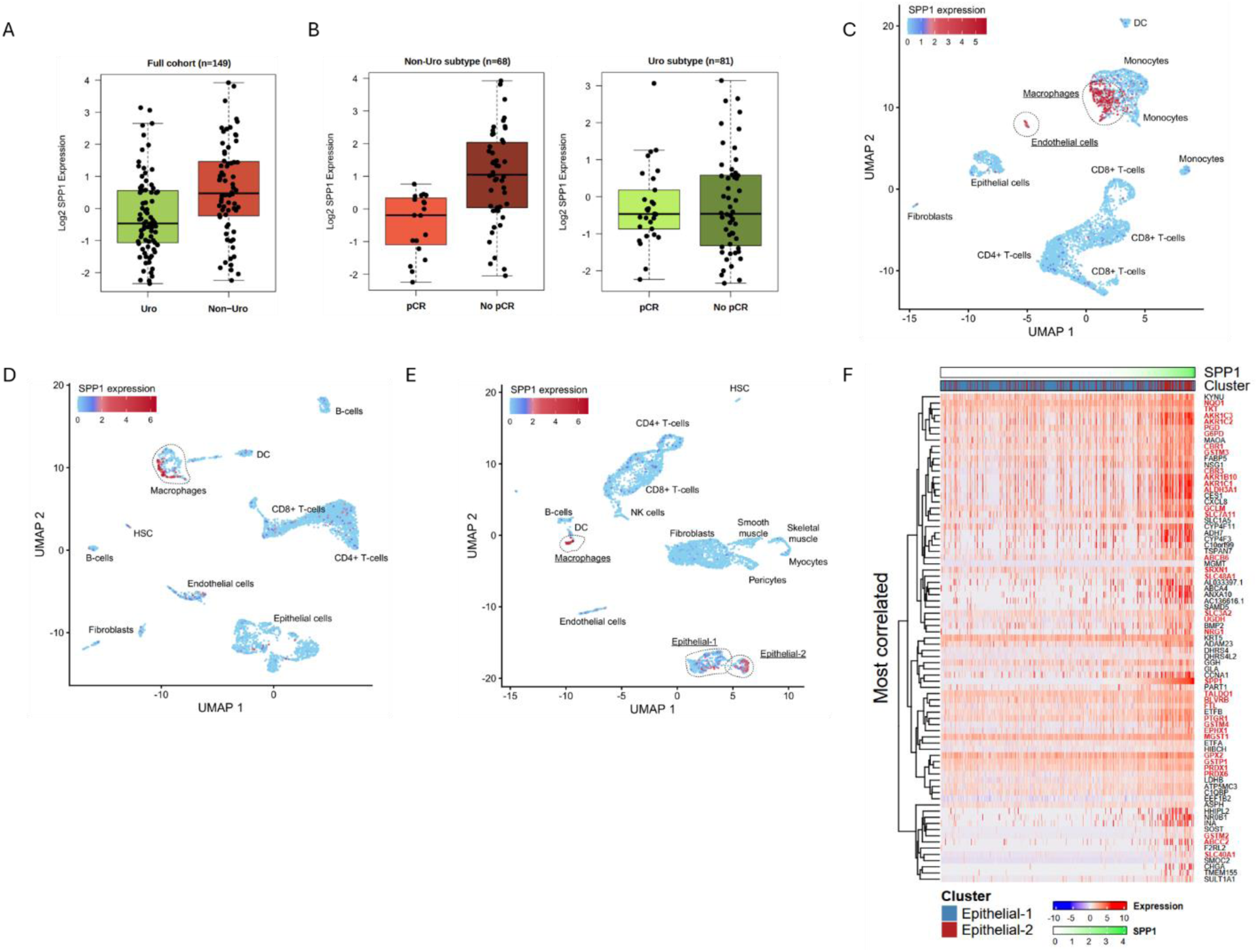
High SPP1 expression is associated with treatment resistance and is detected in macrophages, cancer cells, and endothelial cells. A: Boxplots showing SPP1 RNA expression in the Lund Chemo cohort, stratified into Uro and non-Uro subtypes. B: SPP1 RNA expression in Uro and non-Uro subtypes stratified according to pathologic complete response (pCR) status. C–E: UMAP plots showing cell clustering and SPP1 expression in three tumors with Sc/NE (C), GU (D), and Ba/Sq subtype (E). F: Heatmap showing genes positively correlated with SPP1 in the epithelial clusters of the Ba/Sq tumor shown in (E). Cells are sorted by SPP1 expression, and NRF2 target genes are shown in red.

### *SPP1* mRNA is expressed in macrophages, endothelial cells and urothelial cancer cells

Next, we screened single-cell RNA sequencing (scRNA-seq) data from 21 bladder transurethral biopsy samples and identified three tumors with robust *SPP1* expression. One case was of neuroendocrine-like (Sc/NE) subtype and showed high *SPP1* expression in a subset of endothelial cells and macrophages (Figure 1C). Another tumor had a genomically unstable subtype and expressed *SPP1* only in a subset of the monocyte/macrophage cluster (Figure 1D). Finally, a tumor of the Basal/Squamous (Ba/Sq) subtype, showed robust *SPP1* expression not only in myeloid cells but also in a subpopulation of cancer cells (Figure 1E). Focusing on the cancer cell cluster, we identified the top 79 genes (Spearman’s ρ ≥ 0.25) most strongly correlated with *SPP1* which revealed enrichment of NRF2 target genes (Figure 1F). The *NFE2L2* gene itself was also positively correlated with *SPP1* (ρ = 0.21), suggesting that *SPP1* may be transactivated by NRF2 in urothelial cancer cells. Among the 38 genes negatively correlated with *SPP1* expression (Spearman’s ρ ≤ −0.20) we noted genes involved in antigen presentation on MHC I (*HLA-A*, *HLA-B*, *HLA-C*, *B2M*) (Figure S2).

### SPP1 protein expression in macrophages and cancer cells is associated with cisplatin resistance in non-Uro subtypes

To validate the cellular sources of SPP1 expression identified at the RNA level, we performed multiplex immunofluorescence on TMAs from the Chemo cohort (n=136), using antibodies against SPP1 and markers of macrophages (CD68), epithelial cells (pan-cytokeratin, Pan-CK), and endothelial cells (CD34) (Figure 2A). Similarly to the transcriptomic data, SPP1 protein was undetectable or very low in most tumors (< 1% of SPP1+ cells in 55% of the cases). The tissue cores that stained positive for SPP1 typically contained double positive CD68+SPP1+ cells, most likely corresponding to the macrophage population observed in scRNA-seq. We also observed cores with cancer cells double positive for pan-cytokeratin and SPP1 (Pan-CK+SPP1+). No SPP1 positive endothelial (CD34+) or otherwise unlabeled cells were identified.

**Figure 2:**
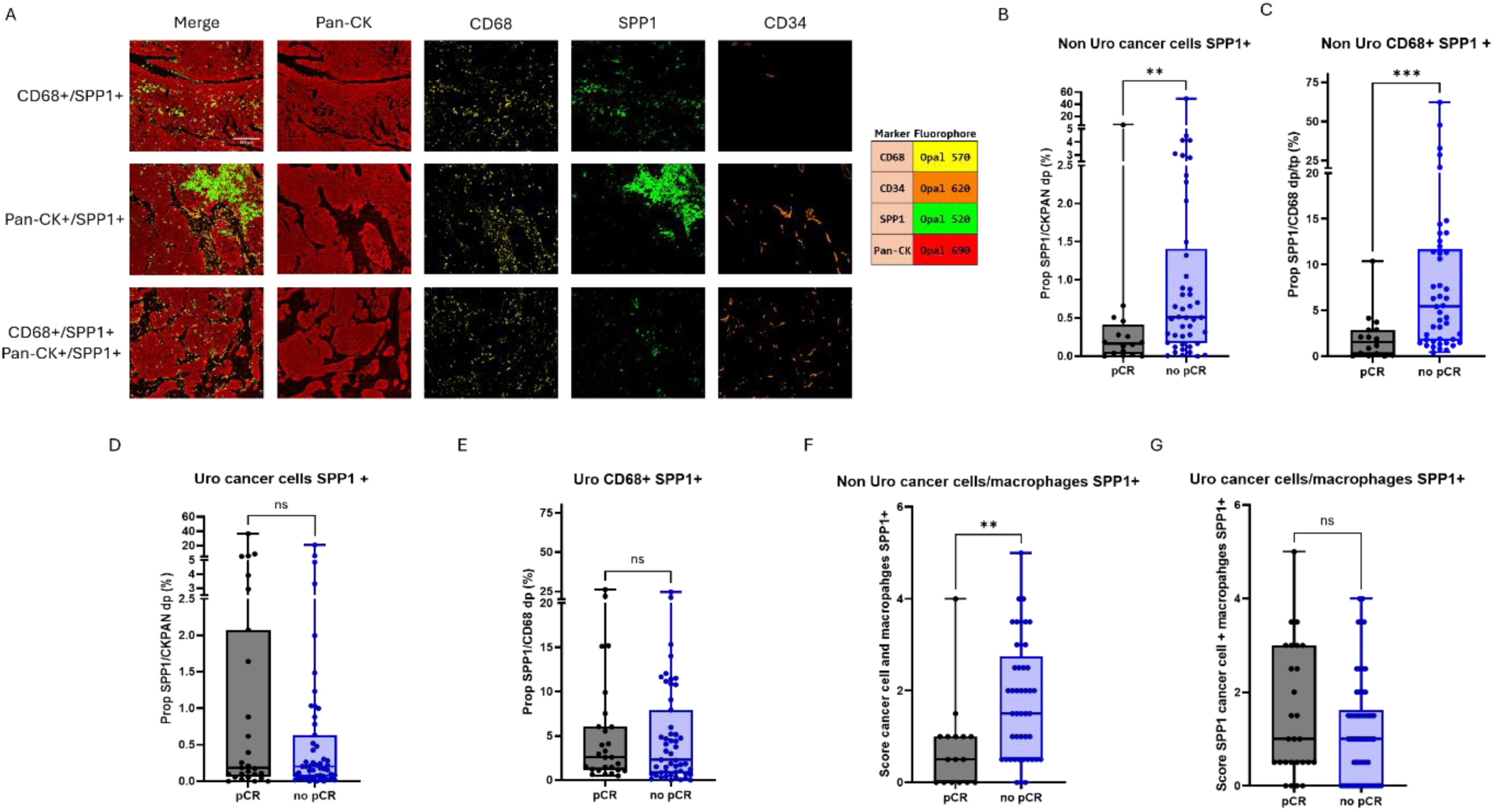
SPP1+ macrophages and cancer cells are both associated with chemotherapy resistance. A: Representative multiplex immunofluorescence images of three TMA cores showing co-staining of SPP1 (green) with CD68 (yellow, top row), and with Pan-CK (red, middle row), but not with CD34 (orange, bottom row). B-E: Proportions of SPP1+ cancer cells and CD68+ cells in the non-Uro molecular subtypes (B-C) and in the Uro subtype (D-E) stratified by treatment response. F-G: Combined score based on SPP1+ cancer cell and macrophage proportions in the non-Uro and Uro subtypes, stratified by treatment response.

Next, we quantified the SPP1+ cells in each tumor by automated cell segmentation and applied a cell type classifier (Figure S3). In non-Uro subtypes, higher proportions of SPP1+ cancer cells (p = 0.0068) and macrophages (p = 0.0004) were significantly associated with non-response to chemotherapy (Figure 2B-C). No association between SPP1+ cell proportions and treatment response was observed in the Uro subtype (p=0.53 and 0.86 respectively) (Figure 2D-E). We then converted the proportions of SPP1+ macrophages and cancer cells into one combined score per tumor (Figure S4) to explore its potential as a predictive tool (Figure 2F-G). In the full cohort and in the Uro subtype, the discriminative power for the combined score on pCR was poor (AUC = 0.577 and 0.554, respectively). In contrast, its discriminatory performance was higher in the non-Uro subtypes (AUC = 0.759; Figure S5).

### Presence of SPP1 protein increases viability of Ba/Sq cancer cells after cisplatin treatment

Following these observations, we sought to determine if SPP1 plays a direct role in the mechanisms underlying treatment resistance in bladder cancer cells. We used the LundTax classifier and public RNA-seq data to select UC cell lines of different subtypes (Figure 3A and Figure S6). The levels of *SPP1* expression varied substantially, with robust expression only in VMCUB1 (Ba/Sq) and SW780 (Uro) cells (Figure 3B). ELISA confirmed that these cell lines secrete SPP1 protein into the culture medium, whereas two SPP1-low cell lines, SCaBER (Ba/Sq) and RT4 (Uro) did not (Figure 3C).

**Figure 3:**
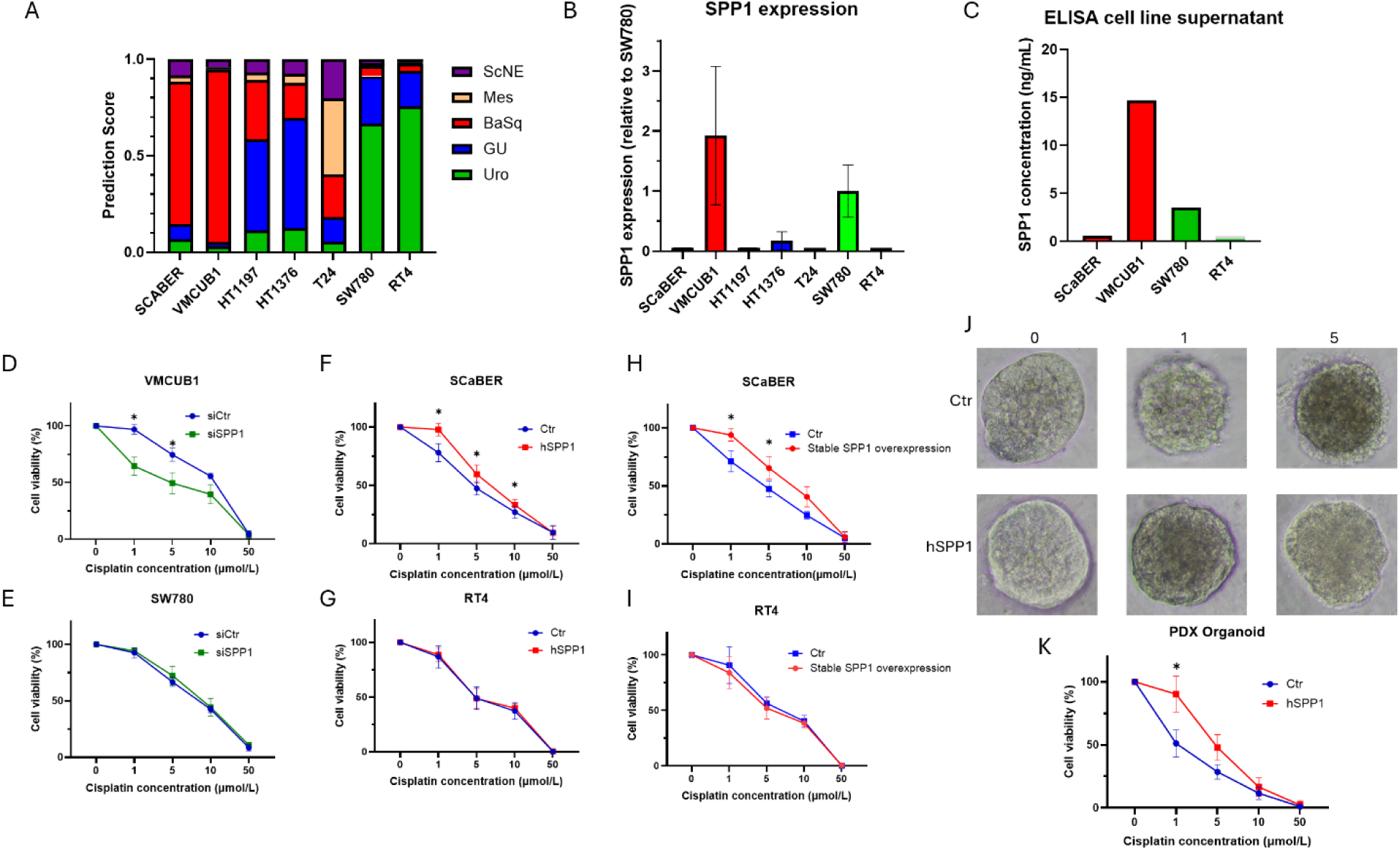
SPP1 expression is associated with cisplatin resistance in the non-Uro cancer cells. A: LundTax molecular subtype classification of the cell lines selected for in vitro analyses based on sequencing data from the DepMap database. B-C: SPP1 expression was evaluated by RT-qPCR (n=3) and ELISA (n=1) in the selected cell lines. D-E: Viability of SPP1-high VMCUB1 (Ba/Sq) (n=4) and SW780 (Uro) (n=3) cells transfected with siRNA targeting SPP1 or a control siRNA after 48 h of cisplatin treatment. F–G: Viability of SPP1-low SCaBER (Ba/Sq) (n=5) and RT4 (Uro) (n=3) cells pretreated with recombinant human SPP1 (hSPP1) followed by 48 h of cisplatin treatment. H-I: Viability of SPP1-low SCaBER (Ba/Sq) (n=5) and RT4 (Uro) (n=5) cells with stable SPP1 overexpression after 48 h of cisplatin treatment. Cell viability in (D-I) was assessed using the MTT assay. J: Representative images of patient-derived organoids (Ba/Sq subtype), with or without hSPP1 pretreatment, treated with 1 or 5 µM cisplatin for 48 h. K: Cell viability of cisplatin treated organoids, with or without hSPP1 pretreatment, assessed using the CellTiter-Glo 3D assay.

To investigate the functional role of SPP1 in cisplatin resistance, we first depleted endogenous SPP1 in VMCUB1 and SW780 cells using siRNAs (Figure S7). Following 48 h of cisplatin treatment, SPP1 depletion significantly increased sensitivity to cisplatin (at 1, 5, and 10 µM concentration) in VMCUB1 cells, but had no effect in SW780 cells (Figure 3D-E). We next examined whether exogenous SPP1 could confer resistance in cells with low endogenous expression. Pretreatment with recombinant human SPP1 (hSPP1) increased cisplatin resistance in SCaBER cells but not in RT4 cells (Figure 3F-G). Addition of hSPP1 to the already high-expressing VMCUB1 and SW780 cells did not alter their cisplatin sensitivity (Figure S9). Interestingly, stable lentiviral overexpression of SPP1 (Figure S8) further enhanced cisplatin resistance in SCaBER cells, including at higher drug concentrations, but had no effect in RT4 cells (Figure 3H–I).

To extend these observations to a more physiologically relevant model, we used organoids derived from a Ba/Sq-subtype patient derived xenograft with low SPP1 expression (Figure S10). Organoids were pretreated with hSPP1 for 24 h, followed by cisplatin treatment. The addition of SPP1 reduced the morphological changes and loss of integrity seen in control organoids treated with 1-5 µM cisplatin (Figure 3J), and significantly improved organoid viability (Figure 3K). In line with the patient cohort data, these findings show that SPP1 can directly promote cisplatin resistance in Basal/Squamous UC cells.

### SPP1-producing macrophages increase Ba/Sq cisplatin resistance

Next, we investigated whether macrophage-derived SPP1 could modulate cisplatin resistance in bladder cancer cells. Human monocytes isolated from healthy donor PBMCs were differentiated into macrophages using either M-CSF or GM-CSF (Figure 4A). Macrophage differentiation was accompanied by increased SPP1 expression, which was more pronounced with M-CSF than GM-CSF stimulation (Figure 4B-C). We then pretreated SCaBER and RT4 cells with conditioned media from M/GM-CSF differentiated macrophages followed by cisplatin treatment. In SCaBER cells, conditioned media induced treatment resistance proportional to the amount of SPP1 contained (Figure 4D), whereas no significant effect was seen for RT4 cells (Figure 4E). We then further activated the M-CSF-differentiated macrophages toward M1- or M2-like phenotypes using IFN-γ or IL-10, respectively. Macrophage polarization had a profound effect on SPP1 expression which was increased by M2- and reduced by M1-activation (Figure 4F). Only the conditioned medium from M2-polarized macrophages caused treatment resistance in SCaBER cells, and the M1-like medium resulted in an increased cisplatin sensitivity (Figure 4G). Together, these results demonstrate the ability of SPP1-expressing macrophages to promote resistance to cisplatin through their secreted factors.

**Figure 4:**
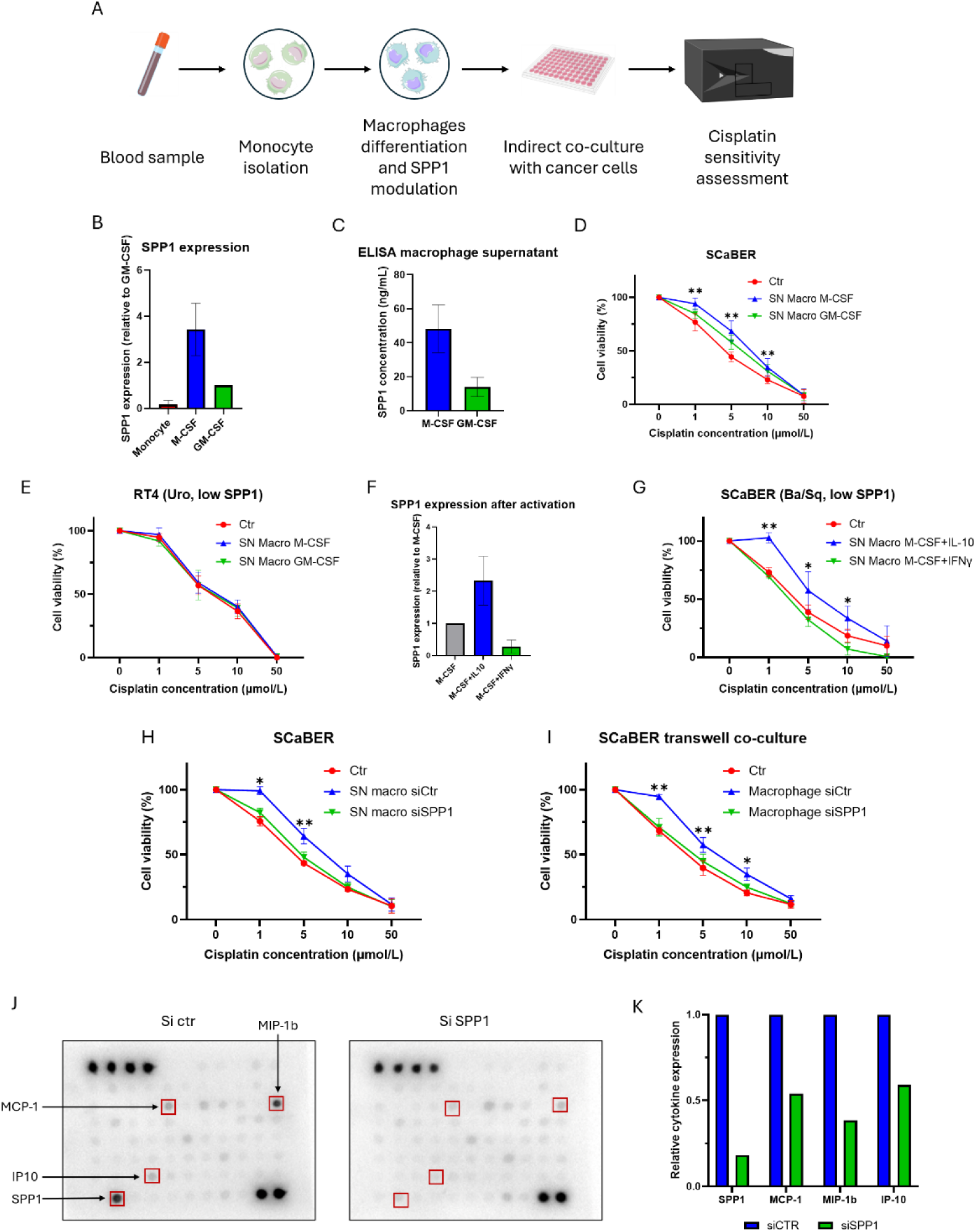
Macrophage-derived SPP1 promotes cisplatin resistance in Ba/Sq cancer cells. A: Schematic workflow of the analysis of the effect of SPP1 produced by macrophages on cancer cells. B-C: SPP1 expression assessed by RT-qPCR and ELISA in monocytes from different donors differentiated into macrophages for 5 days in the presence of 100 ng/mL M-CSF or GM-CSF. D-E: Viability of SCaBER (Ba/Sq) and RT4 (Uro) cells pretreated with conditioned media from M-CSF or GM-CSF differentiated macrophages, followed by cisplatin treatment for 48 h. F: SPP1 expression by RT-qPCR in M-CSF differentiated macrophages polarized with IFN-γ (M1-like) or IL-10 (M2-like) for 48 h. G: Viability of SCaBER (Ba/Sq) cells pretreated with conditioned media from polarized macrophages after 48 h of cisplatin treatment. H-I: Viability of SCaBER (Ba/Sq) cells either pretreated with conditioned media from, or co-cultured in Transwell chambers with M-CSF differentiated macrophages transfected with control siRNA or siRNA targeting SPP1, after 48 h of cisplatin treatment. J-K: Cytokine array assessment and densitometric analysis (ImageJ) of conditioned media from macrophages transfected with control siRNA or siRNA targeting SPP1. All viability assessments were done by MTT assay. All experiments were performed with n = 4 biological replicates. SN = supernatant.

To determine if the treatment resistance of the SCaBER cell line was directly mediated by SPP1, macrophages differentiated with M-CSF for 5 days were transfected with control or SPP1-targeting siRNAs (Figure S11). The subsequent treatment experiments using conditioned media revealed that *SPP1* knockdown greatly reduced the treatment resistance conferred by the transferred macrophage medium, suggesting direct involvement (Figure 4H). We also performed indirect co-culture of SCaBER cells and macrophages using a Transwell assay. Also in this setting, co-culture with SPP1-secreting macrophages promoted cisplatin resistance, whereas *SPP1* silencing inhibited this effect (Figure 4I). To determine if the observed effect was mediated by SPP1 or indirectly through SPP1-dependent changes in other secreted factors, we analyzed macrophage conditioned media derived from two donors, with or without *SPP1* knockdown using cytokine arrays (Figure 4J and Figure S12). Across both donors, *SPP1* silencing had limited effects on the cytokine secretion profile. Apart from SPP1 itself, the chemokines MCP-1 (CCL2), MIP-1b (CCL4) and IP-10 (CXCL10) showed apparent changes in one donor. However, we could confirm by RNA-seq that SCaBER cells do not express any of the known receptors for these chemokines (Figure S13). Cytokine signals were then quantified, and spots with signal intensity exceeding twice the background were included. Only SPP1 was differentially expressed in both donors, implicating it as the mediator of cisplatin resistance in the macrophage-conditioned media (Figure S14).

### SPP1-induced intrinsic chemoresistance depends on αV integrin but not CD44

To identify how SPP1 exerts its effect on cancer cells, we first analyzed the expression of CD44, a well-established receptor for SPP1, in the Chemo cohort. Tumors with a non-Uro subtype (where SPP1 is linked to resistance) were divided into quartiles based on their total CD44 RNA expression. In each CD44-quartile, high SPP1 expression remained associated with chemotherapy resistance (Figure 5A). Furthermore, TMA staining with an anti-CD44 antibody revealed no significant association with response regardless of the molecular subtype (Figure 5B-C).

**Figure 5:**
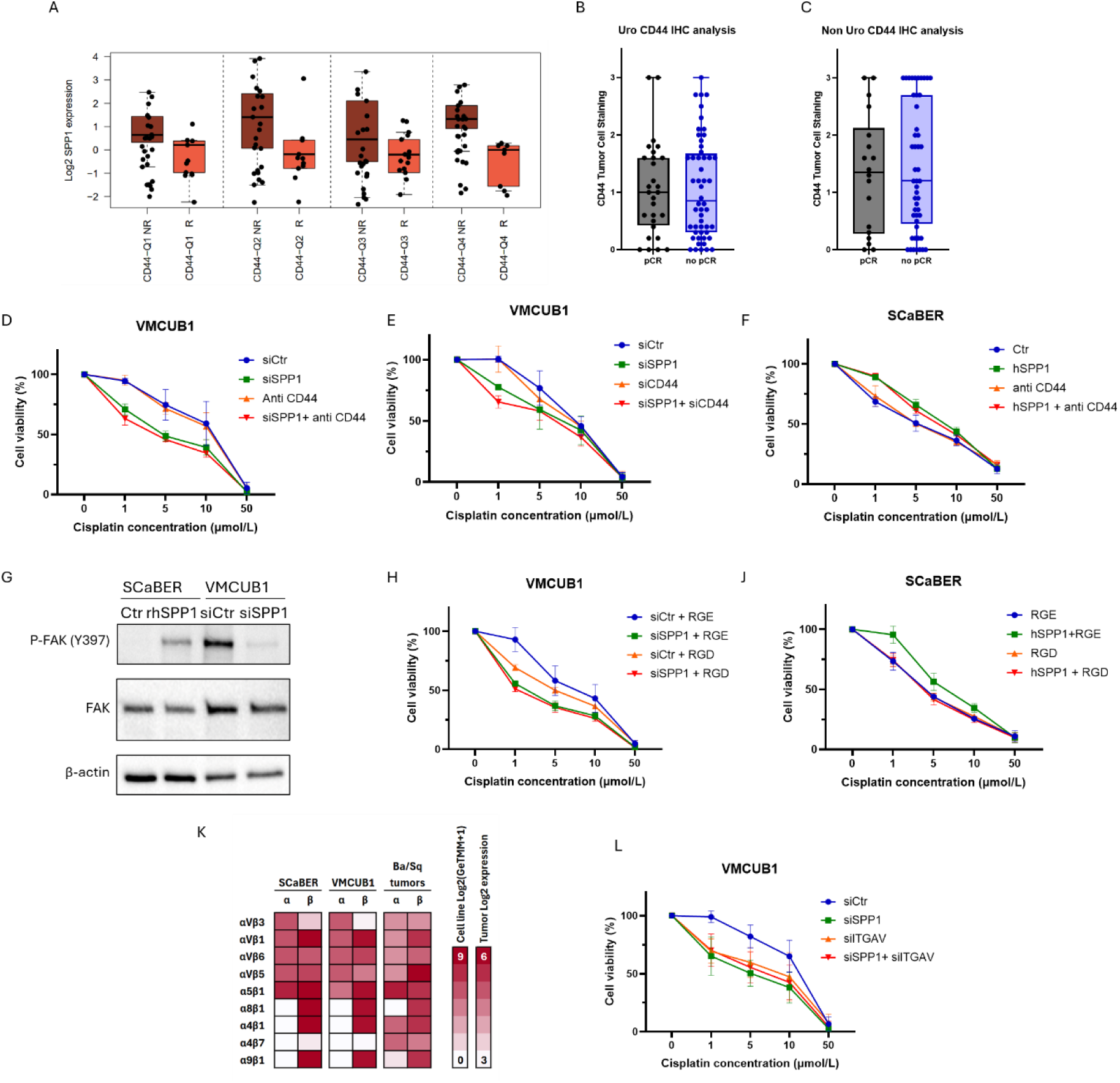
SPP1 mediates cisplatin resistance of Ba/Sq cells via RGD-dependent αV-Integrin binding. A: SPP1 expression levels in tumors with non-Uro subtype, stratified into quartiles based on their CD44 expression, and within each quartile by response-status. SPP1 expression was higher in non-responders irrespective of CD44 expression levels. B-C: CD44 IHC staining quantified from TMA cores of the Lund Chemo cohort was neither associated with pathologic response in the Uro subtype, nor in the non-Uro subtypes. D-E: Viability of VMCUB1 cells transfected with either siRNA targeting SPP1 or control siRNA in combination with a CD44-blocking antibody or siRNA targeting CD44, after 48 h of cisplatin treatment. F: Viability of SCaBER cells pretreated with hSPP1 in combination with a CD44-blocking antibody. G: Western blot showing phosphorylated FAK in SCaBER cells treated for 1 h with hSPP1, and VMCUB1 cells treated for 24 h with siRNA targeting SPP1. H-J: Viability of SCaBER and VMCUB1 cells with SPP1 modulation (added to SCaBER in H, and knocked down in VMCUB1 in J) in combination with an RGD peptide inhibiting integrin signaling or a control peptide (RGE). K: RNA expression levels of integrin pairs which may be potential SPP1 receptors. Mean values of triplicate RNA-seq runs (SCaBER and VMCUB1 cell lines) and Ba/Sq subtype tumors in the Chemo cohort (n=25). L: Viability of VMCUB1 cells transfected with siRNA targeting SPP1 in combination with siRNA targeting ITGAV, after 48 h of cisplatin treatment. All viability assessments were done by MTT assay. All experiments were performed with n = 3 biological replicates.

To assess the direct contribution of CD44 to SPP1-mediated chemoresistance, VMCUB1 cells were transfected with siRNA targeting SPP1, alone or in combination with a CD44-blocking antibody or siRNA targeting CD44. As previously observed, SPP1 knockdown increased sensitivity to cisplatin. In contrast, CD44 blocking alone reduced cell viability (Figure S15) but did not alter the cellular response to cisplatin. Combined inhibition of CD44, by siRNA or antibody, and SPP1 appeared additive, suggesting that they have independent effects on viability at baseline and upon treatment, respectively (Figure 5D and E, Figure S15). SCaBER cells were also treated with hSPP1 in combination with a CD44-blocking antibody prior to cisplatin exposure. As before, SPP1 increased resistance regardless of CD44 blockade (Figure 5F).

We then analyzed the involvement of integrins, the second major group of SPP1 receptors. To assess the ability of SPP1 to activate integrin receptors we stimulated SCaBER cells for 1 h with hSPP1 or knocked down SPP1 by siRNA in VMCUB1 cells before measuring integrin-mediated phosphorylation of FAK. Recombinant hSPP1 led to increased FAK phosphorylation in the SCaBER cells, whereas SPP1 knockdown in VMCUB1 cells inhibited this activation (Figure 5G), suggesting SPP1 might bind Ba/Sq cancer cells via cell surface integrins.

A small peptide containing the integrin-binding RGD-motif found in multiple ECM proteins can act as a competitor for SPP1 binding and inhibits downstream integrin signaling [Liaw et al., 1994]. We treated the VMCUB1 cell line with siRNA targeting SPP1 combined with RGD peptide. Blocking the SPP1-integrin interaction increased sensitivity to cisplatin. Furthermore, its combination with SPP1 knockdown showed no additive effect, suggesting that both presence of SPP1 and its ability to bind integrins are necessary for resistance (Figure 5H). This was subsequently confirmed in SCaBER cells, where the addition of RGD also inhibited the treatment resistance induced by addition of hSPP1 (Figure 5J), confirming the involvement of integrins in SPP1-mediated chemoresistance in both Ba/Sq cell lines.

To identify the integrin pair(s) mediating the effects of SPP1, we analyzed the expression of integrin heterodimers that have been reported to bind SPP1 [Lund et al., 2009]. The αV and α5 subunits were expressed in both cell lines and in the Ba/Sq patient tumors, and their most likely dimerization partners were β1, β5, and β6 (Figure 5K). The only α5-containing integrin reported to bind SPP1, α5β1, requires cleavage of SPP1 by thrombin [Barry et al., 2000] which was not expressed by SCaBER or VMCUB1 cells. We therefore silenced integrin αV by siRNA, either alone or in combination with SPP1 knockdown in VMCUB1 cells. Silencing of αV significantly increased sensitivity to cisplatin in this high SPP1 expressing cell line, similar to the effect seen with SPP1 knockdown. Furthermore, inhibition of SPP1 and integrin αV did not produce an additive effect, indicating they may interact (Figure 5L). These findings implicate αV integrins and not CD44 as a mediator of SPP1-induced cisplatin resistance in Ba/Sq bladder cancer cells.

### SPP1 attenuates the cisplatin-induced transcriptional response of Ba/Sq cells

To further investigate the mechanisms underlying SPP1-mediated cisplatin resistance, RNA-seq was performed in the SCaBER and VMCUB1 cells, following modulation of SPP1 expression. SCaBER cells were thus subjected to stable SPP1 overexpression or treated with hSPP1, whereas VMCUB1 were transfected with siRNA targeting SPP1. Cells were subsequently exposed to cisplatin and harvested for transcriptome analysis by RNA-seq (Figure 6A).

**Figure 6:**
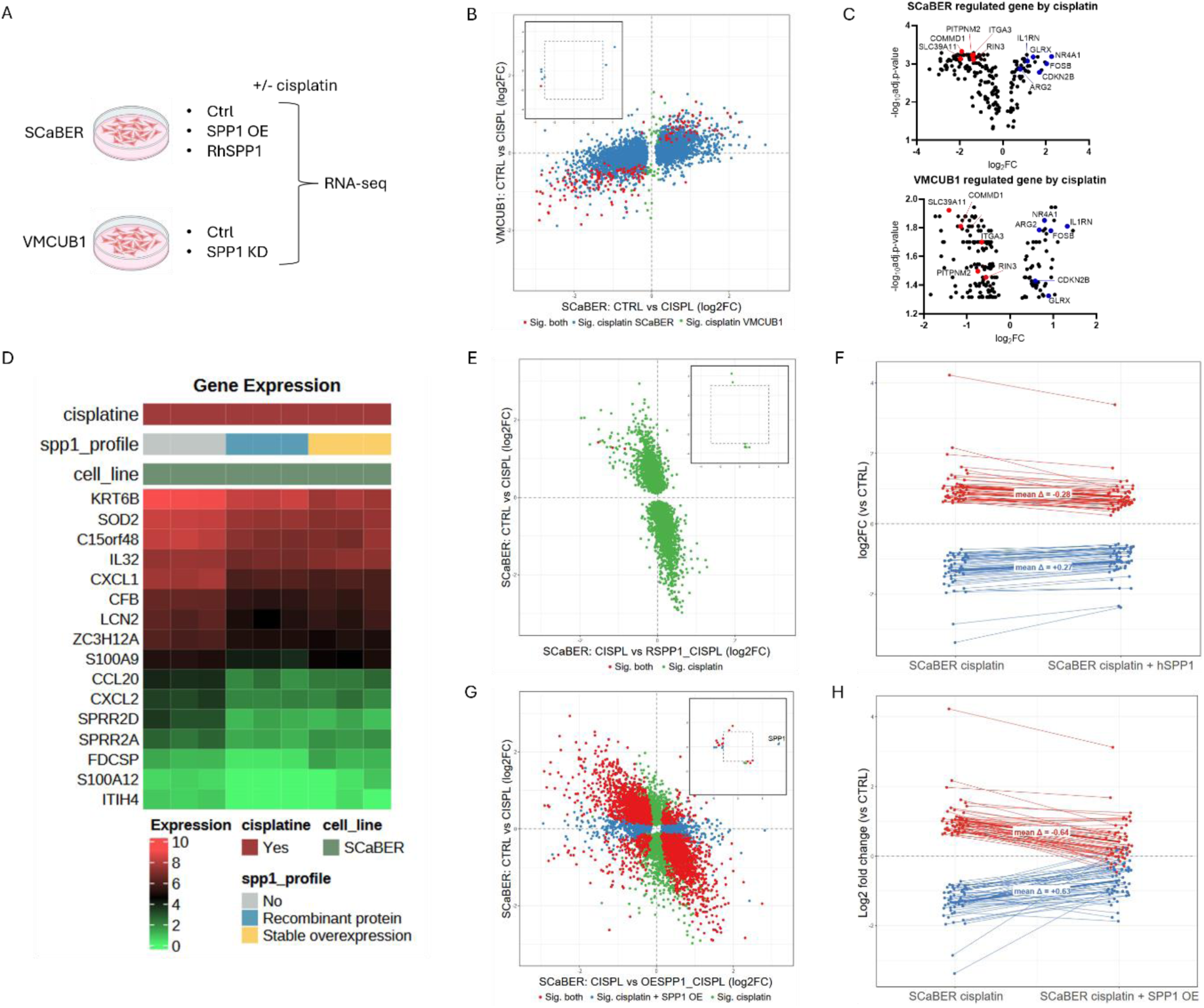
SPP1 overexpression reverses the transcriptional response to cisplatin in SCaBER cells. A: Schematic representation of the experimental conditions analyzed in triplicate by RNA-seq. B: Scatter plot showing genes significantly induced or repressed by cisplatin treatment in SCaBER and VMCUB1 cells (adjusted p-value ≤ 0.05). C: Volcano plots of genes significantly modulated by cisplatin treatment in both Ba/Sq cell lines. Selected upregulated (blue) and downregulated (red) genes are annotated on the graph. D: Top 16 genes (p.adj < 0.2) with reduced expression in cisplatin treated SCaBER cells pretreated with hSPP1. Note the lower expression also with stable SPP1 overexpression. E: Scatter plot comparing the transcriptional changes in SCaBER cells by cisplatin treatment alone (y-axis) versus adding hSPP1 to cisplatin treated cells. F: Connected dot charts quantifying the reversal of the top 50 cisplatin responsive genes in SCaBER cells by the addition of hSPP1 protein. G: Scatter plot comparing the transcriptional changes in SCaBER cells by cisplatin treatment alone (y-axis) versus stable overexpression of SPP1 in cisplatin treated cells. Note the broad reversal (negative correlation) of cisplatin responsive genes by SPP1. H: Connected dot charts quantifying the reversal of the top 50 cisplatin responsive genes in SCaBER cells by stable SPP1 overexpression.

As expected, cisplatin treatment induced genes involved in apoptosis regulation, stress response, and metabolic adaptation, with significant overlap between the cell lines (p < 0.0001) (Figure 6B and S16). Repressed genes also showed a significant overlap (p < 0.0001), and involved regulation of cytoskeleton, vesicle transport, and cell cycle (Figure S16). However, a strong correlation between gene length and downregulated expression indicated that transcriptional stalling at cisplatin induced DNA crosslinks [Merav et al., 2024] could explain most of the repressed genes (Figure S17). The shared differentially expressed genes following cisplatin treatment are shown in Figure 6C with full results provided in Table S2. In SCaBER cells, addition of hSPP1 alone did not alter baseline gene expression (Figure S18). However, under cisplatin treatment *CXCL1*, *CFB*, and *SOD2* showed significantly reduced expression in the presence of exogenous SPP1. When the adjusted p-value threshold was relaxed to < 0.2 (still corresponding to raw p < 0.0002), 16 genes showed reduced expression (Figure 6D). Notably, despite only contrasting by presence of hSPP1 or not, (both conditions being after cisplatin treatment), 15/16 genes were also significantly induced by cisplatin treatment alone compared to control. This was also generally noted - genes induced or repressed by cisplatin alone tended to be reversed by the presence of exogenous SPP1 (Figure 6E and F). We then examined the same comparison but with stable lentiviral overexpression of SPP1 by the cancer cells. Compared to addition of recombinant protein, SPP1 overexpression resulted in the same reversal pattern but with stronger effect and more significant genes (Figure 6G and H). Following these observations in the SPP1-low SCaBER cell line, we anticipated that siRNA-mediated knockdown of SPP1 would amplify the transcriptional response to cisplatin in the SPP1-high VMCUB1 cells. However, that was not the case (Figure S19), indicating that the global transcriptional changes from overexpressing and knocking down SPP1 in Ba/Sq cells under cisplatin treatment are not symmetrical. The induced genes when SPP1 was knocked down in VMCUB1 cells might provide a clue to compensatory mechanisms triggered by SPP1 deprivation. The top induced compensatory genes were involved in antioxidant defense and metal buffering (*HMOX1*, *MT1M*, *MT1F*, *TXNIP*) and several TGF-beta receptors were also induced (*ACVR1C*, *TGFBR3*, *TGFBR2*, *BMPR1B*), whereas, notably, the vitamin D inactivating enzyme *CYP24A1* was repressed when SPP1 was knocked down. In conclusion, cisplatin treatment of SPP1-low Ba/Sq cells leads to transcriptional changes in hundreds of genes. This response is greatly attenuated when SPP1 protein is added or overexpressed. Conversely, knockdown in SPP1-high cells, induced compensatory alterations in oxidative stress response genes and TGF-beta receptors.

## Discussion

Recent literature indicates that intratumoral SPP1 expression is an emerging biomarker for poor patient outcomes and resistance to various cancer treatment modalities. This includes chemotherapy [Tang et al., 2026], but also radiotherapy [Zhang et al., 2024], targeted therapy [Wang et al., 2026], and immunotherapy in solid cancers e.g. squamous cell carcinoma of the head and neck, non small-cell lung cancer, and castration resistant prostate cancer [Bill et al., 2023; Zhang et al., 2026; Lyu et al., 2025]. The main mechanism underlying SPP1-associated therapy resistance has been heavily focused on local immune dysfunction in which SPP1+ TAMs keep T lymphocytes excluded from tumor compartments and in an exhausted state. Few studies have described a direct effect of SPP1 protein mediating platinum resistance of cancer cells [Qian et al., 2021], and such a role has not previously been described in UC.

Here, we precisely map the cells expressing SPP1 protein in these tumors. In addition to the well described SPP1+ TAMs in UC [Chen et al., 2025; Carvalho et al., 2026; Tran et al., 2026], we also identify many tumors with SPP1 expression in the cancer cells. Expression by cancer cells has only rarely been described [Ma et al., 2026], but we could show that its association with resistance is similar to that of macrophage derived SPP1. Single cell analysis of SPP1+ cancer cells revealed a co-expression signature implicating NRF2 as upstream regulator of SPP1. In addition to NRF2 itself (*NFE2L2*) and canonical targets like *NQO1* involved in detoxification of radical oxygen species, SPP1 expressing cells also displayed upregulated glutathione (GSH) synthesis pathway, including the critical transporters for uptake of cystine and glutamate (*SLC1A5* and *SLC7A11*), typical for NRF2 driven cancers [Sayin et al., 2017]. Furthermore, the signature included key enzymes in the pentose phosphate pathway, lipid metabolic genes, glutathione S-transferases, and efflux pumps such as multidrug resistance-associated proteins 1/2 (encoded by *ABCC1* and *ABCC2*), which export GSH-conjugated xenobiotics including cisplatin [Cui et al., 1999]. This SPP1+ cancer cell expression profile included all categories of NRF2 target genes [Hayes et al., 2014], and it closely mimicked the novel Ba/Sq subgroup described by Ungureanu et al., characterized by an NRF2-driven metabolic shift with activated PI3-K/mTOR signaling [Ungureanu et al., 2025]. Of the top 10 coding genes upregulated in their signature, all 8 metabolic genes (*ALDH3A1*, *GSTA1*, *AKR1B10*, *CYP4F3*, *SLC7A11*, *DAPL1*, *CYP4F11*, and *GPX2*) were among our top SPP1 correlating genes. Conversely, SPP1 was upregulated in *NFE2L2* DLG-region mutated tumors in their novel subgroup. Activated NRF2 and the associated changes in glutathione dynamics have been shown to cause cisplatin resistance in UC samples and in experimental models [Hayden et al., 2014; Kim et al., 2023]. Taken together, SPP1 is likely an NRF2 target gene in UC cells, as suggested by studies in macrophages [Schaer et al., 2025].

Analysis of pretreatment tumor tissue by immunofluorescence demonstrated that SPP1-positive cancer cells were either scattered or focally clustered. Yet, the SPP1-induced treatment resistance was not partial, as would be expected for an intrinsic effect limited to a subpopulation of cancer cells. Activating NRF2 mutations can protect neighboring cells, as has been seen for UV-induced damage in the skin where gradients of glutathione and cysteine form a protective shield around the mutant cells [Schäfer et al., 2010]. Thus, the finding that SPP1 protein reduced cisplatin-induced cell death in Ba/Sq cell lines regardless of its source (endogenous, recombinant, overexpressed, or macrophage-derived), makes SPP1 a likely candidate for mediating such a shield effect on neighboring cancer cells, while simultaneously exerting immunosuppression.

While CD44 can be one important receptor for SPP1, e.g. when acting as a cytokine on various immune-cells, the present findings identified αV-integrin with either of β-subunits 1, 5, or 6 as the likely receptor mediating resistance of Ba/Sq cancer cells. This result differs from a recent study that found CD44 expressed on cancer cells in proximity of TAM-derived SPP1 and suggested this interaction is responsible for the chemoresistant phenotype [Carvalho et al., 2026]. Another study generated CD44-deficient cell lines which were found to have increased sensitivity to cisplatin [Zhou et al., 2025]. We observed reduced cell viability with an antibody blocking CD44, but the drop in viability occurred already before cisplatin treatment and did not appear to be specifically involved in the resistance conferred by SPP1. In contrast, inhibition of arginine-glycine-aspartate (RGD)-dependent integrin signaling appeared to be involved since knock-down of Integrin αV, or its inhibition through RGD, resulted in similar increases in cell death as accomplished with SPP1 knockdown.

To further understand how SPP1 mediates cisplatin resistance, we altered SPP1 expression in two different Ba/Sq cell lines, treated with cisplatin, and analyzed expression patterns by RNA-seq. As expected, this approach identified hundreds of genes induced and repressed by cisplatin treatment. Notably, the more sensitive SCaBER cell line (IC50 3.89 µM) with low SPP1 had 28-fold more significant genes compared to the more resistant (IC50 10.27 µM) SPP1-high VMCUB1 cells. When SPP1 was overexpressed in SCaBER prior to treatment, the number of significant genes went down by 28%. Conversely, after SPP1 knockdown in VMCUB1, the number of differentially expressed genes upon cisplatin treatment increased dramatically (from 238 to 1510), showing that presence of SPP1 has broad inhibitory effects on the transcriptomic response to cisplatin. When this effect was quantified in cisplatin treated SCaBER cells with or without SPP1 overexpression, 3435 genes were altered in both comparisons, of which the vast majority (3054, 89%) showed opposite directionality when SPP1 was overexpressed. This broad reversal of the transcriptomic response to cisplatin by SPP1 manifested as a global negative correlation already when adding recombinant SPP1 at the start of the experiment and was further strengthened by continuous overexpression. Such a broad attenuation of the global changes induced by cisplatin is fully consistent with the stress protection model described above. Cells under the protective SPP1 “shield” are more tolerant to the increased cellular stress associated with cisplatin treatment and thus respond less. A more specific hint to the stress protective function of SPP1 was obtained by studying compensatory expression changes in the highly aggressive VMCUB1 cells. Knockdown of SPP1 alone caused substantial changes in gene expression (981 significant genes), and the top induced genes *HMOX1*, *MT1M*, *MT1F*, *TXNIP*, as well as *PLLP* and *SBF2* suggest roles for SPP1 in antioxidant defense, metal buffering and perhaps suppression of autophagy also in the absence of treatment. Among genes downregulated by SPP1 knockdown, we noted *CYP24A1* suggesting that antitumor effects of active vitamin D might be inhibited in the SPP1+ state. Upon SPP1 knockdown and subsequent cisplatin treatment, changes in *CYP24A1*, *HMOX1* and metallothioneins were once again observed, along with 0.98-1.44-fold upregulation of several TGF-β receptors (*ACVR1C*, *TGFBR3*, *TGFBR2*, *BMPR1B*) and *AGR2*. None of these receptors were induced by cisplatin treatment alone indicating that TGF-β driven growth arrest and stress adaptation may compensate for SPP1 function under treatment.

While this study establishes a causal role for SPP1 in chemoresistance of Basal/Squamous UC, the work has limitations. First, the clinical associations derive from non-randomized retrospective cohorts and need validation in data from clinical trials such as VESPER [Groeneveld et al., 2025]. Prospective validation will be feasible in the Swedish observational RNA-seq study UROSCANSEQ [Liedberg et al., 2023]. Another study limitation is that the scRNA-seq analysis was based on a single SPP1+ Ba/Sq case, reflecting the relative scarcity of this subset of tumors. Larger single-cell and spatial transcriptomic datasets might be critical to understand systemic therapy response [Grande et al., 2026] and verify that NRF2 drives heterogeneous SPP1 expression in cancer cells. The treatment experiments were performed in vitro using conventional cell-lines, although the most central result – the increased viability when SPP1 protein is added prior to treatment – was also shown in an in-house Ba/Sq organoid model. Although cisplatin-based NAC for UC is replaced by the peri-operative combination of enfortumab vedotin and pembrolizumab, cisplatin-based chemotherapy will remain an important treatment option, as second-line regimen and in healthcare systems where the newest drugs are not available. Furthermore, a potential problem is that SPP1-high Basal/Squamous tumors may be resistant to multiple therapies. If so, vulnerabilities highlighted here and elsewhere may be interesting to pursue. It has been suggested that NRF2 itself can be an effective target for tumors with the SPP1 signature, based on lung cancer trial data [Ungureanu et al., 2025]. Alternatively, disruption of SPP1-integrin interactions, e.g. by the peptide drug 7aaRGD, could reverse therapy resistance in experimental gliomas [Ellert-Miklaszewska et al., 2025]. Other avenues of targeting the SPP1 co-expression program might take aim at CYP24A1 downstream of SPP1, or metabolic enzymes like PTGR1 and AKR1C3 which can activate potent alkylating pro-drugs LP-184 and AST-3424 [Kulkarni et al., 2021; Meng et al., 2021]. Both enzymes ranked among the top 15 correlating genes with SPP1 in cancer cells, suggesting an opportunity to target otherwise highly resistant SPP1+ urothelial cancers.

In conclusion, we found that SPP1, expressed by macrophages or by cancer cells, mediates cisplatin resistance by binding αV-integrins on the surface of Basal/Squamous cancer cells. This subgroup of tumors likely derives no benefit from cisplatin-based chemotherapy, but their dependency on SPP1 for therapy resistance could potentially be targeted.

## Funding

This project has received funding from the European Union’s Horizon 2020 research and innovation programme under the Marie Skłodowska-Curie grant agreement No. 847583. This work was supported by the Swedish Cancer Society (CAN 2022/1971 and CAN 2023/2807), the Hjelm Family Foundation for Medical research, Mrs. Berta Kamprad’s Cancer Foundation, Swedish Research Council (2021-00859), a regional agreement between Lund University and Region Skåne, respectively (ALF), Skåne County Council’s Research and Development Foundation, Skåne University Hospital Research Funds, Swedish Cancer and Allergy Foundation, Swedish Society of Medicine, the Cancer Research Fund at Malmö General Hospital, Cancerfoundation Kronoberg, Sjöberg Foundation, Mrs. Berta Kamprad’s Cancer Foundation (grant to the L2CancerBridge program at CREATE Health Cancer Center), Maud and Birger Gustavsson Research Foundation, Anna-Lisa and Sven-Eric Lundgren Research Foundation, Gösta Jönsson Research Foundation, the Foundation of Urological Research (Ove and Carin Carlsson Bladder Cancer Donation), and Hillevi Fries Research Foundation.

## Authors’ contributions

AZ and GS designed the project and performed the cohort analysis. PE conducted the single-cell RNA-seq analysis. LT optimized and performed the IHC staining. AZ and GS carried out the IHC and IF evaluations. AZ, ZB, CB, and VS conducted the in vitro experiments. CM, GS, and AZ performed the RNA-seq analysis. AZ, GS, KL, and FL interpreted the results and wrote the manuscript. All authors reviewed and edited the manuscript.

## Acknowledgments

The authors would like to acknowledge Center for Molecular Diagnostics, Clinical Genomics Lund, SciLifeLab and Center for Translational Genomics, Lund University, for providing expertise and service with sequencing and analysis.

## Competing interests

The authors do not have a competing interest.

## Notes

### Competing Interest Statement

The authors have declared no competing interest.

