## Supplementary material for "SPP1 mediates cisplatin resistance in Basal/Squamous urothelial cancer cells via alphaV-integrin": Figure S1-S19 and Table S1

**Table S1. Antibody panel and staining characteristics for multiplex immunofluorescence.**

| Antibody | Clone | Vendor | Primary antibody dilution | Antibody incubation time/temperature (°C) | Antigen retrieval (time/temperature (°C)) | Opal | Opal dilution | Opal incubation time/temperature (°C) |
|---|---|---|---|---|---|---|---|---|
| CD68 | PG-M1 | Agilent Technologies | 1:100 | 32min/37°C | CC (40min/95°C) | Opal 570 | 1:150 | 16min 37°C |
| CD34 | Qbend10 | Leica Biosystems | 1:30 | 32min/37°C | CC1 (8min/100°C) | Opal 620 | 1:150 | 16min 37°C |
| SPP1 | Polyclonal | Atlas antobodies | 1:200 | 32min/37°C | CC1 (8min/100°C) | Opal 520 | 1:75 | 16min 37°C |
| Pan-CK | CKAE1/3 | Agilent Technologies | 1:100 | 32min/37°C | CC2 (8min/100°C) | Opal 690 | 1:100 | 16min 37°C |

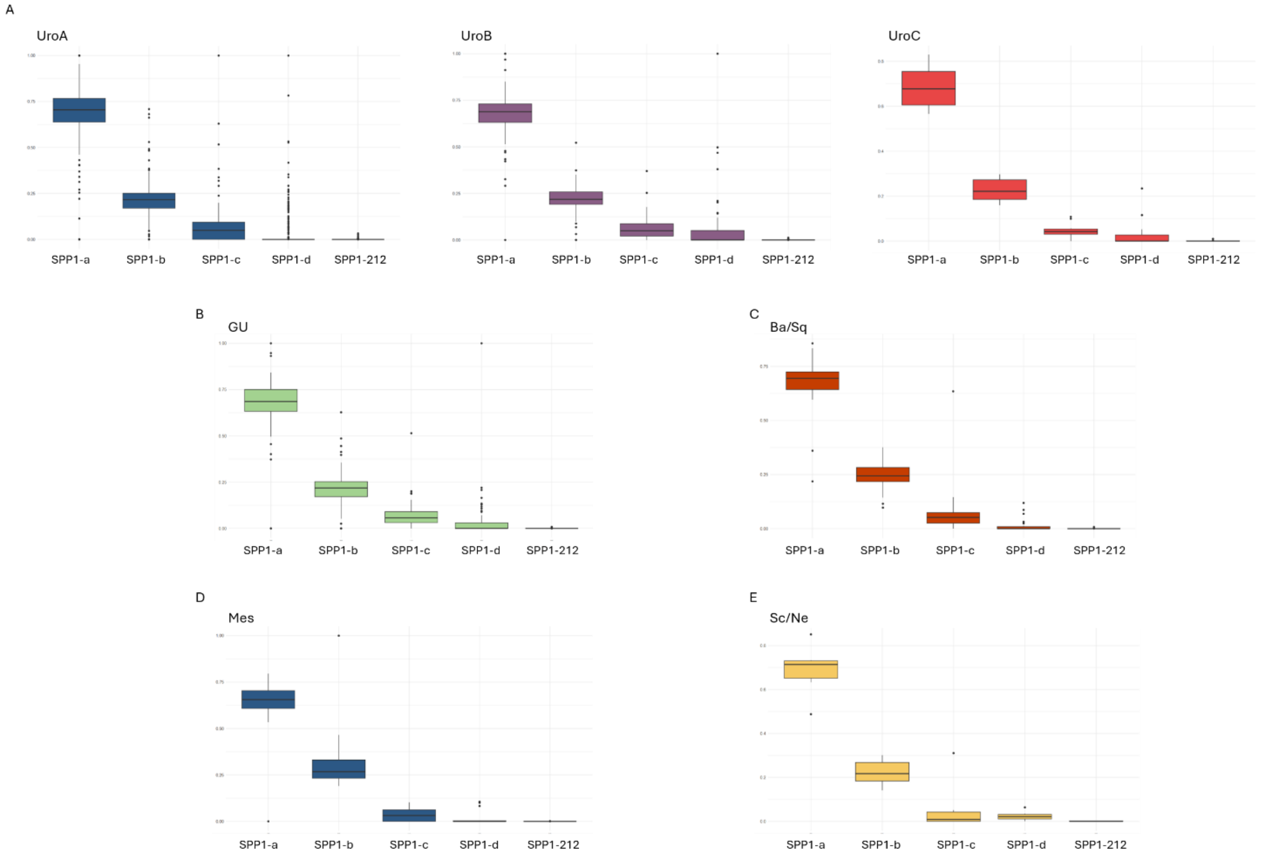


**Figure S1: SPP1 isoform A is the most highly expressed isoform across subtypes**. *Distribution of SPP1 isoforms across the subtypes Uro (A), GU (B), Ba/Sq (C), Mes (D) and ScNE (E) in the UROSCANSEQ.*

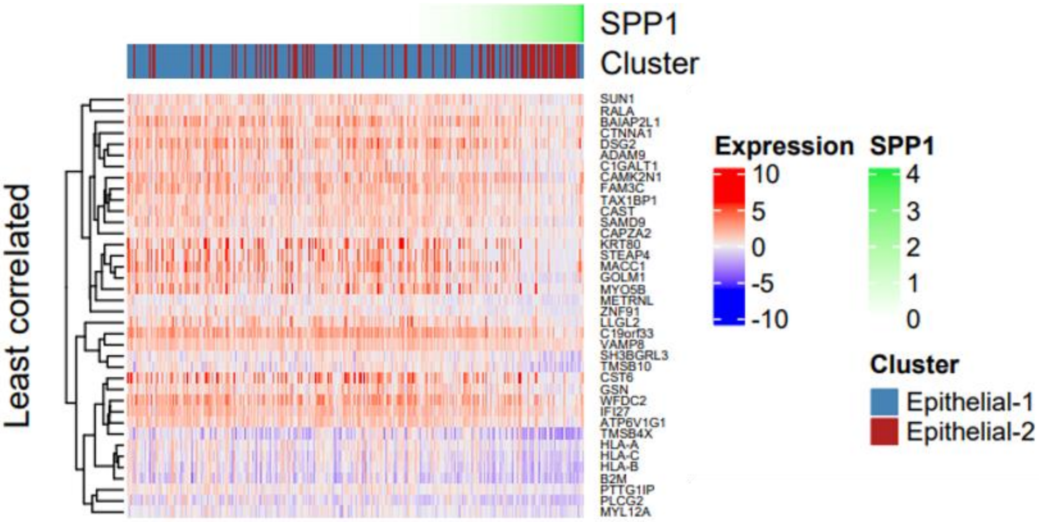


**Figure S2: No distinct transcriptional signature is associated with genes negatively correlated with SPP1 expression.** *Heatmap showing the 38 genes negatively correlated with SPP1 expression (Spearman’s* $\rho \leq -0.20$*) in the epithelial cell cluster of the Ba/Sq case.*

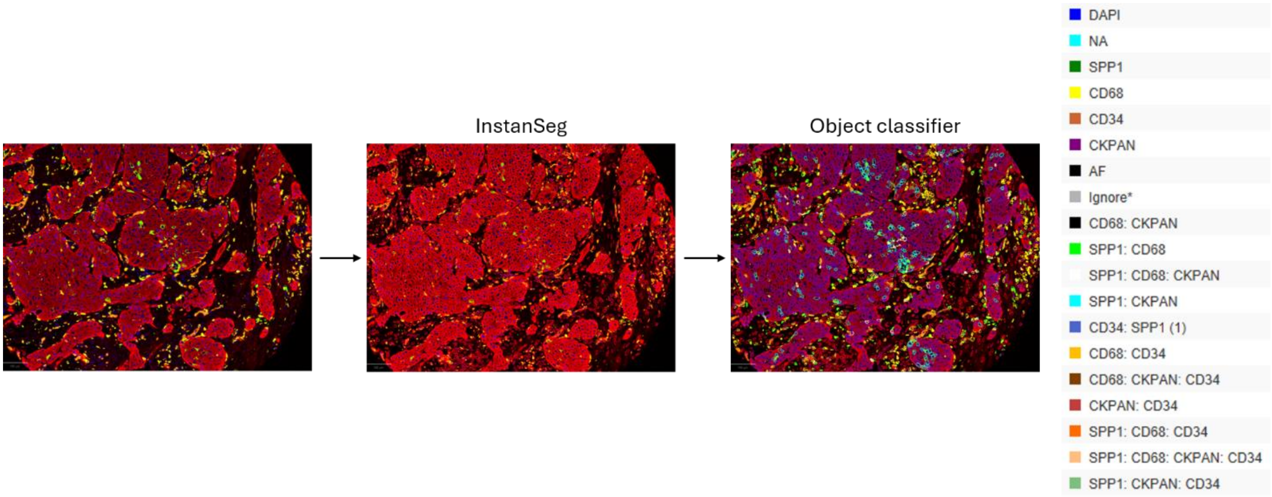


**Figure S3: Cell segmentation and classification.** *Cell segmentation was performed using the InstanSeg extension in QuPath based on DAPI, CD68, Pan-CK, and CD34 staining. A composite classifier was subsequently applied to identify and classify cell types according to the expression profiles of these markers.*

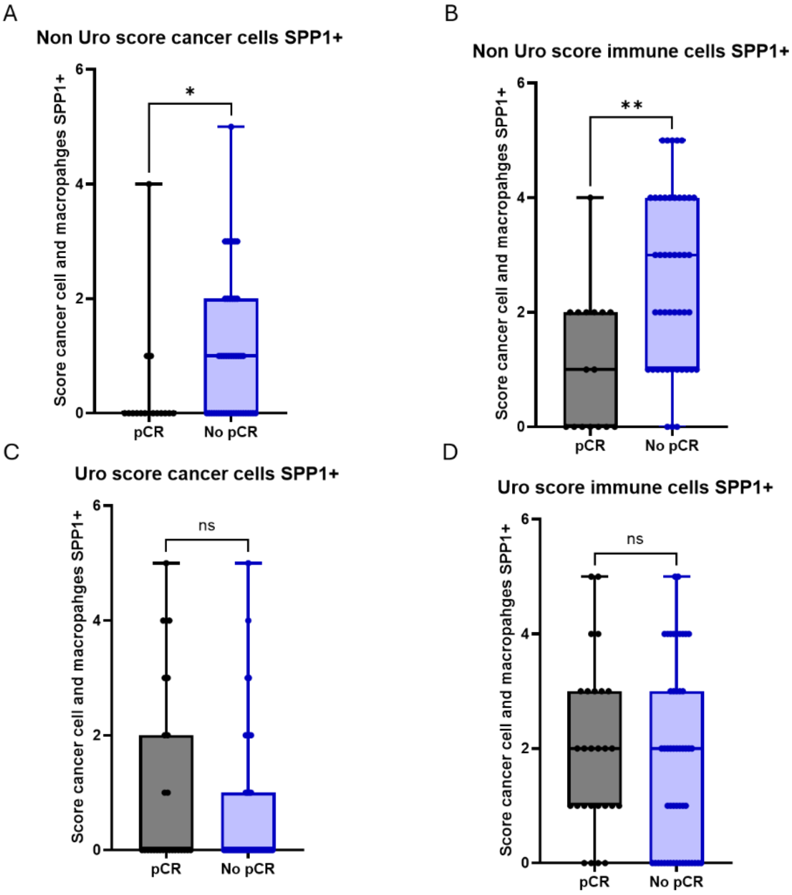



**Figure S4: High scoring of SPP1 in cancer cells and macrophages is associated with chemo resistance.** *Proportion of SPP1+ cancer cells (A and C) and macrophages (B and D) were converted into scores, and these scores was subsequently correlated with treatment response in the non-Uro (A and B) and Uro (C and D) subtype*

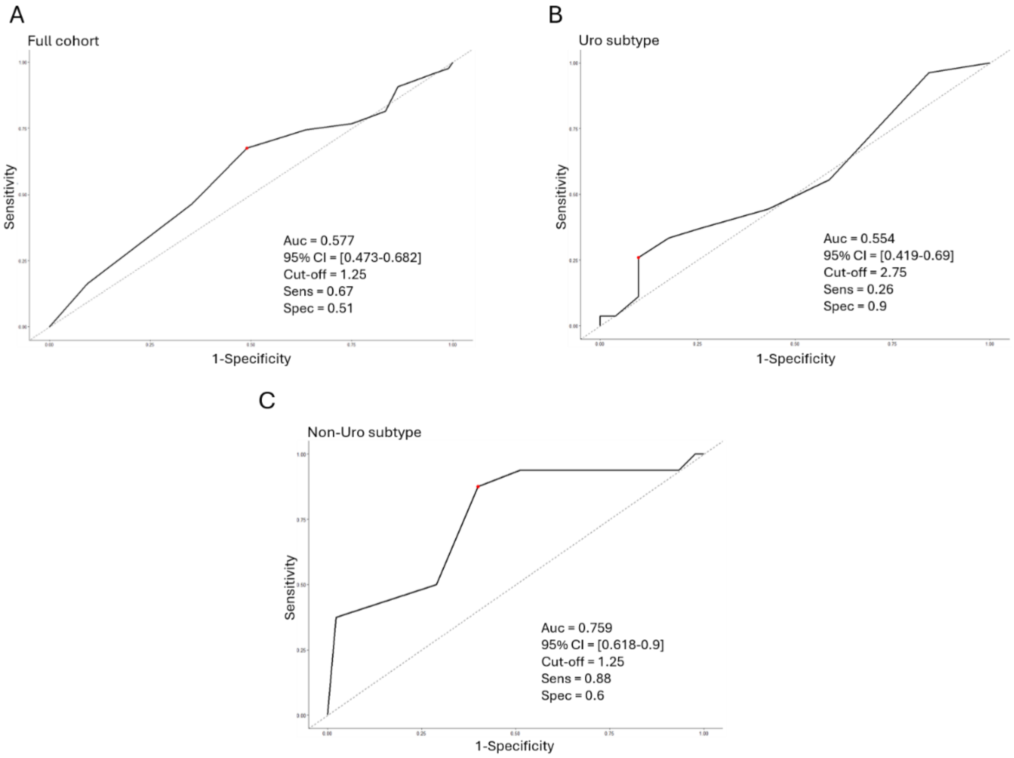



**Figure S5: Multiplex IF evaluation of SPP1 predicts PCR in the Lund cohort in a subtype-specific manner.** *ROC curves analysis showing the predictive performance of multiplex IF evaluation of SPP1 for pCR in the chemo-cohort were performed in the full cohort (A) as well as in the Uro (B) and non-Uro (C) subtypes. The AUC and corresponding 95% CI, cut-off value, sensitivity and specificity are shown.*

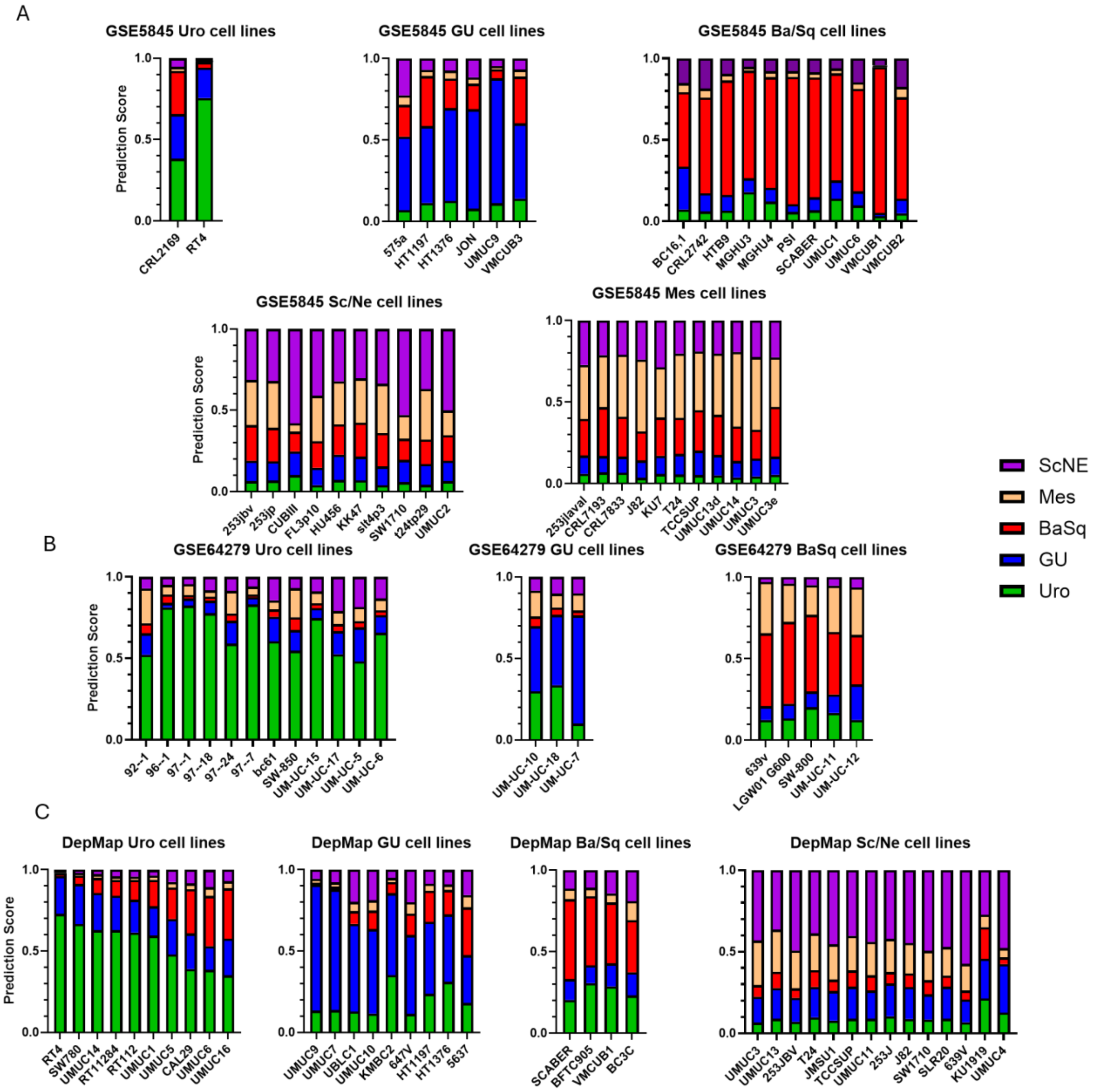


**Figure S6: GSE5845 subtype classification.** *LundTax molecular subtype classification of the cell lines from the GSE5845 dataset (A), GSE64279 database (B) and the DepMap ressources (C).*

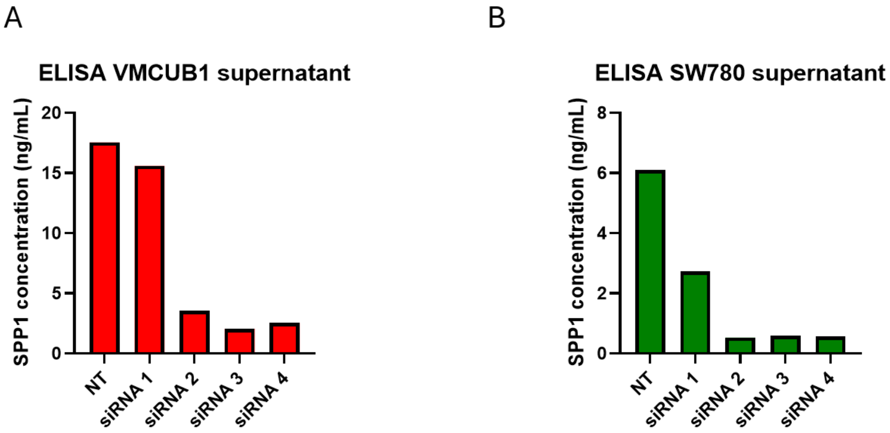


**Figure S7: siRNA targeting SPP1 inhibits SPP1 secretion.** *VMCUB1 (A) and SW780 (B) cells were transfected with siRNA targeting SPP1 for 24 hours. SPP1 levels in the culture medium were subsequently quantified by ELISA.*

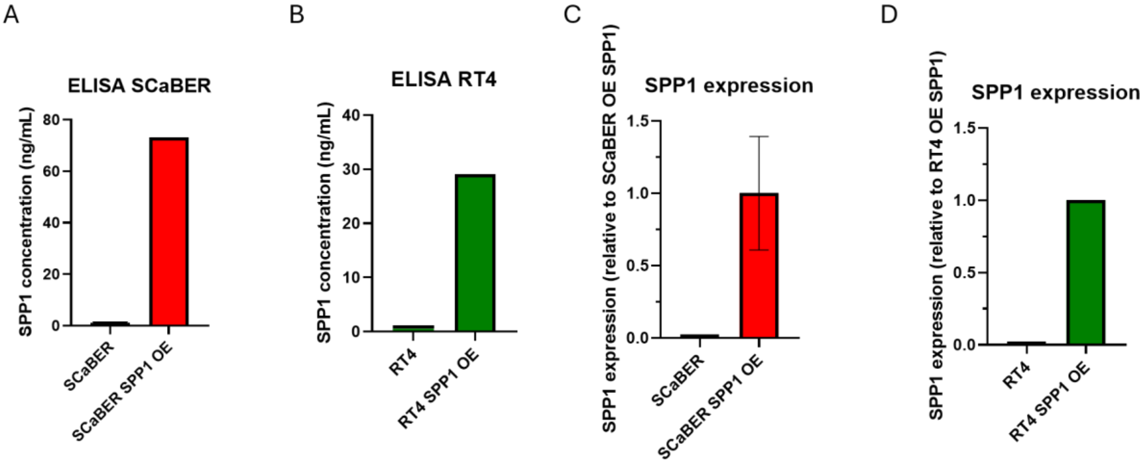


**Figure S8: Analysis of SPP1 stable overexpression in the SCaBER and RT4 cell lines.** *A and B: SCaBER (A) and RT4 (B) cells were transduced with either the SPP1-Myc-DDK-Puro or Myc-DDK-Puro plasmid. Following selection with 1 µg/mL puromycin, SPP1 levels in the culture medium were quantified by ELISA. C and D: SPP1 expression was subsequently assessed by RT-qPCR.*

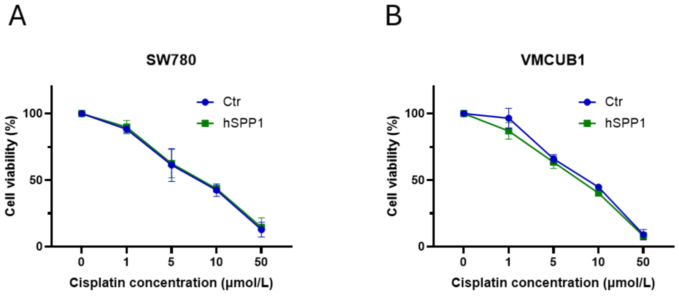


**Figure S9: Exogenous recombinant SPP1 does not affect treatment resistance in SPP1-expressing cells.** *Ba/Sq VMCUB1 cells (A) and urothelial SW780 cells (B) were pretreated with recombinant human SPP1 , followed by treatment with cisplatin at various concentrations for 48 h. Cell viability was assessed using the MTT assay.*

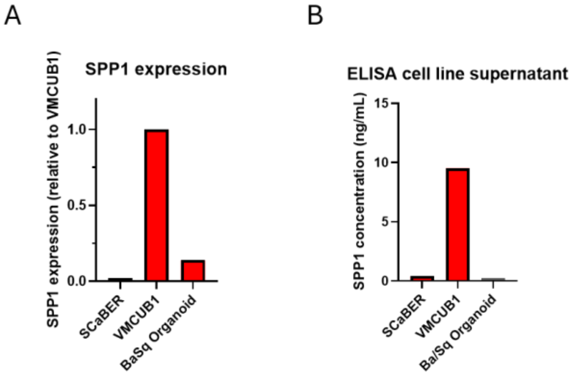


**Figure S10: The Ba/Sq organoid model does not express SPP1.** SPP1 expression in the Ba/Sq subtype organoid model was assessed by RT-qPCR (A) and ELISA (B) and compared with that observed in Ba/Sq subtype cell lines.

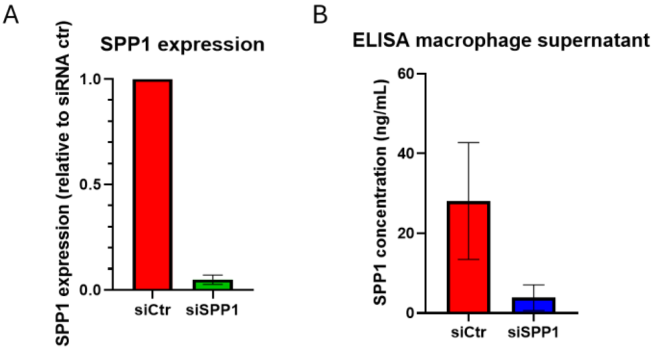


**Figure S11: siRNA targeting SPP1 efficiently inhibits SPP1 expression and secretion in primary macrophages.** *Primary macrophages were transfected with control siRNA or siRNA targeting SPP1 for 48 hours. The culture medium was replaced after 4 hours and again after 24 hours. SPP1 expression and SPP1 levels in the culture medium were assessed by RT-qPCR (A) and ELISA (B), respectively.*

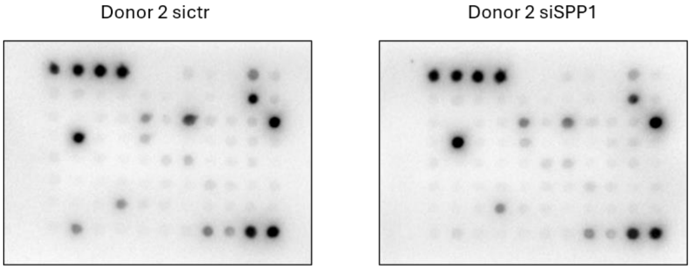


**Figure S12: SPP1 inhibition induces only minor changes in the macrophage secretory profile in a donor-dependent manner.** Macrophages were transfected for 48 hours with control siRNA or siRNA targeting SPP1. The culture medium was subsequently collected and analyzed using a cytokine array.

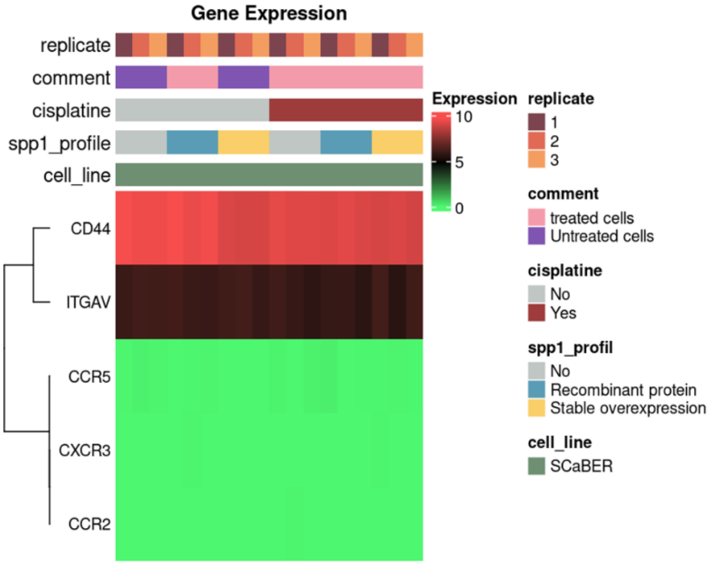


**Figure S13: SCaBER cells lack the receptors required for cytokine signaling in response to SPP1.** A heat map generated from RNA-sequencing data shows the expression of the CCR5, CXCR3, and CCR2 receptors in SCaBER cells treated or untreated with cisplatin.

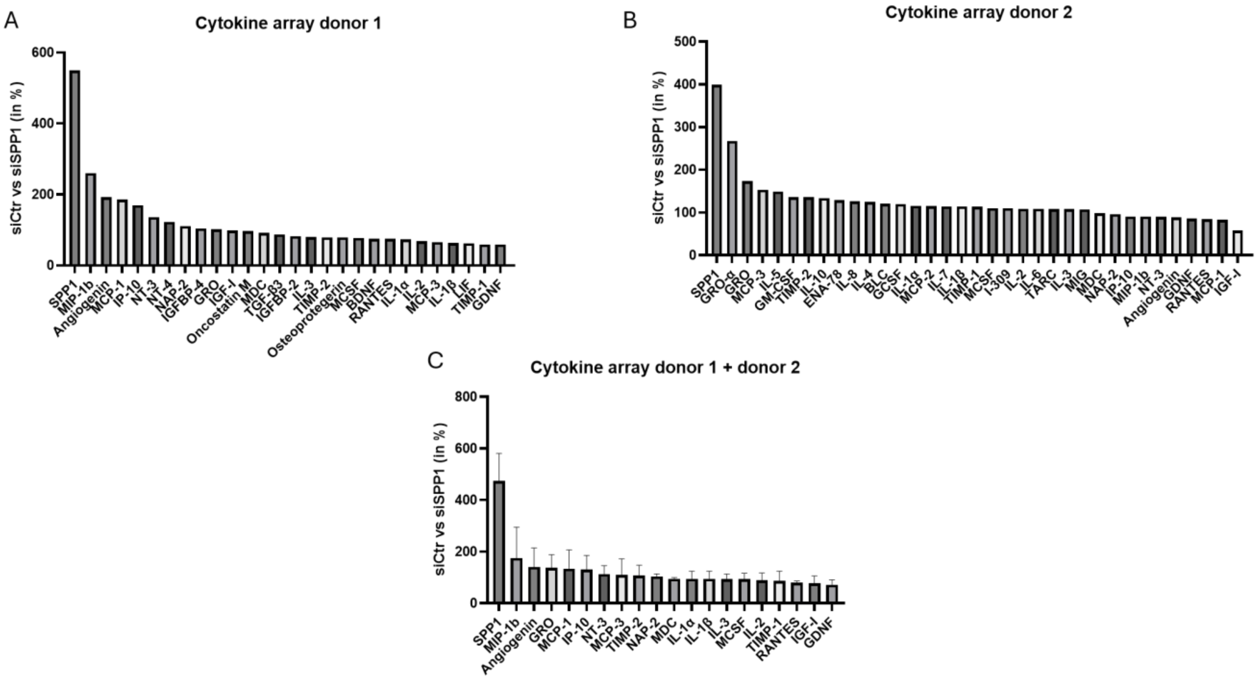


**Figure S14: SPP1 has only a minor, donor-dependent effect on the secretory profile of macrophages.** *Densitometric quantification of cytokine secretion by macrophages from donor 1 (A), 2 (B) and combined (C). The signal in the siCtrl condition was normalized to the corresponding siSPP1 condition and expressed as a percentage.*

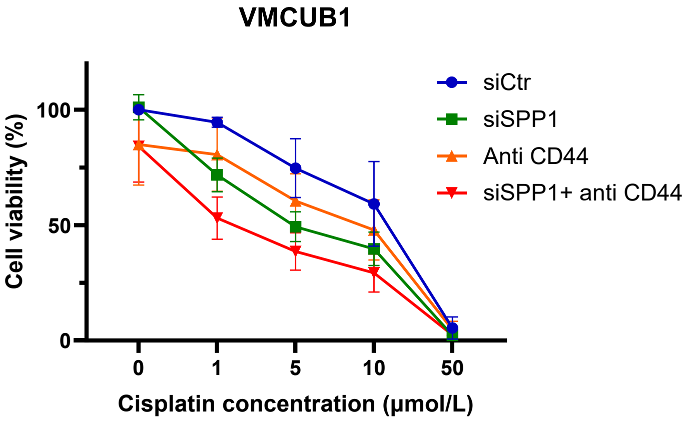


**Figure S15. CD44 inhibition reduces cell viability without affecting cisplatin resistance.** *VMCUB1 cells were subjected to reverse transfection with control siRNA (siCtrl) or siRNA targeting SPP1, pretreated with a control antibody or an anti-CD44 antibody, and subsequently treated with cisplatin at various concentrations for 48 h. Cell viability was assessed using the MTT assay.*

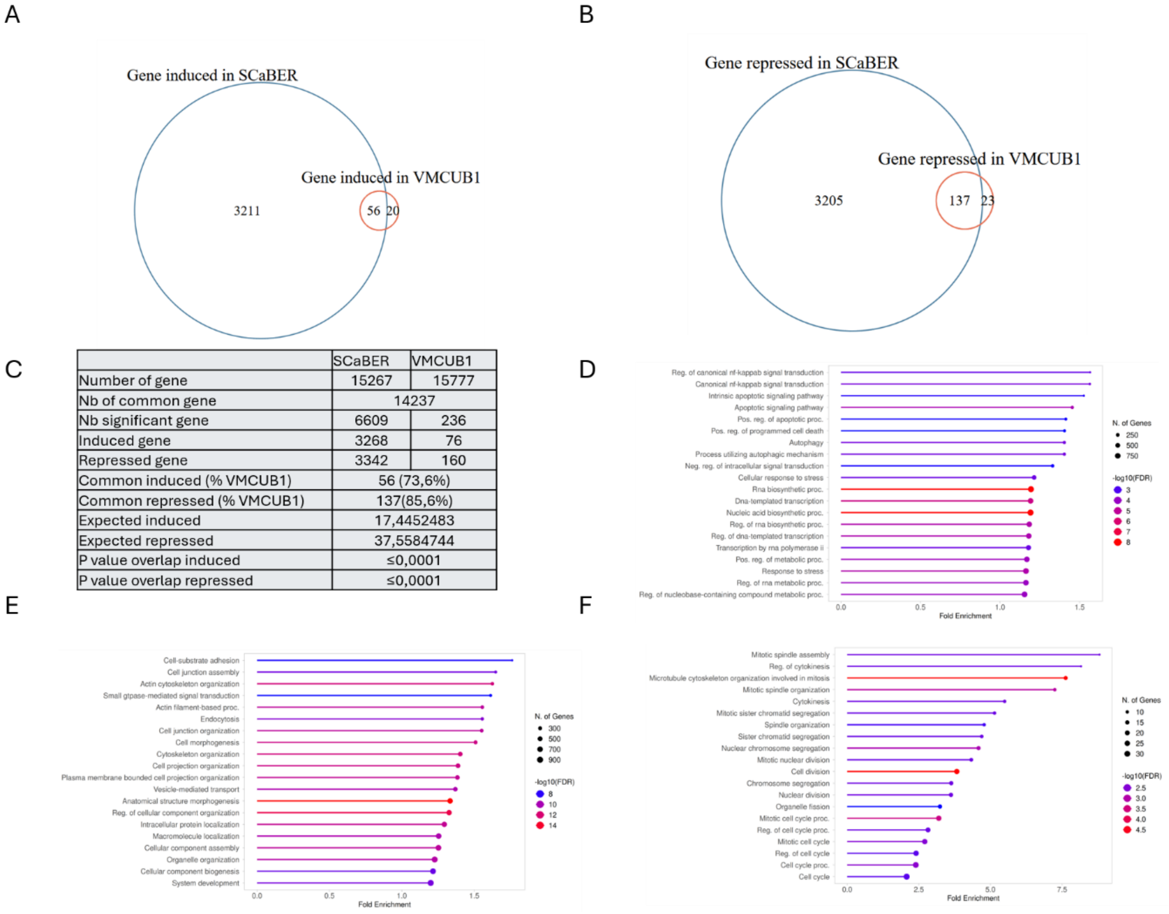


C

| | SCaBER | VMCUB1 |
| --- | --- | --- |
| Number of gene | 15267 | 15777 |
| Nb of common gene | 14237 | |
| Nb significant gene | 6609 | 236 |
| Induced gene | 3268 | 76 |
| Repressed gene | 3342 | 160 |
| Common induced (% VMCUB1) | 56 (73,6%) | |
| Common repressed (% VMCUB1) | 137(85,6%) | |
| Expected induced | 17,4452483 | |
| Expected repressed | 37,5584744 | |
| P value overlap induced | ≤0,0001 | |
| P value overlap repressed | ≤0,0001 | |



**Figure S16: Cisplatin induces a significantly overlapping transcriptional response in the SCaBER and VMCUB1 Ba/Sq cell lines.** *A–B: Venn diagrams showing genes induced (A) and repressed (B) in response to cisplatin treatment, based on RNA-seq results from SCaBER and VMCUB1 cell lines. C: Summary table showing the number of genes induced or repressed by cisplatin in each cell line, their overlap, and the statistical significance of the observed overlap. D–F: Gene Ontology (GO) term analysis of cellular processes associated with genes induced by cisplatin in SCaBER cells (D) and genes repressed by cisplatin in SCaBER (E) and VMCUB1 (F) cells.*

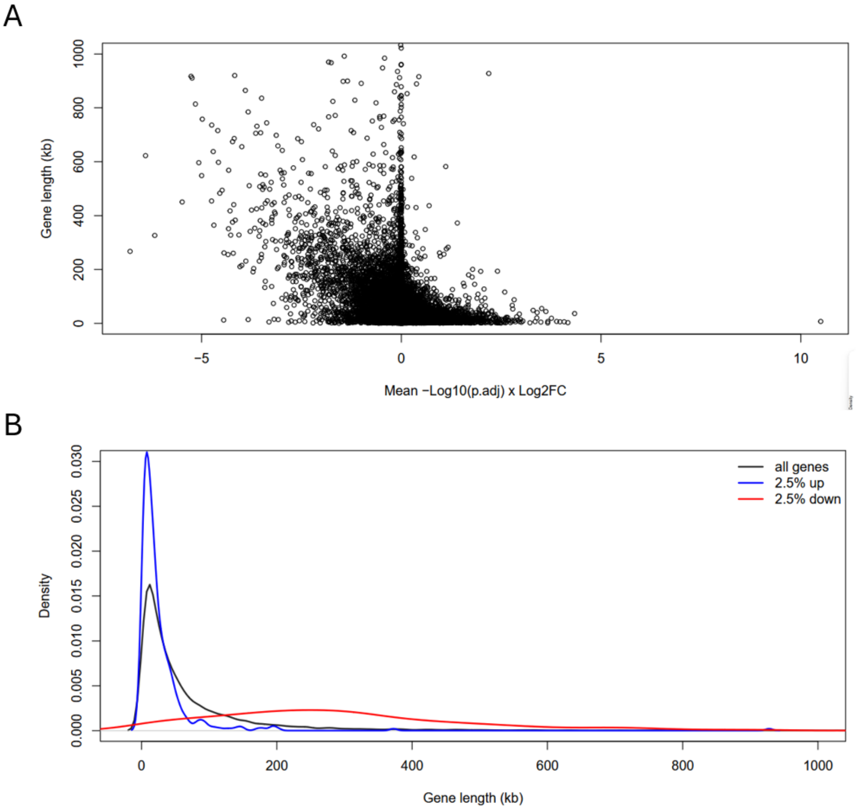


***Figure S17: Gene length correlates with transcriptional downregulation following cisplatin treatment.*** *A: Scatterplot showing the relationship between gene length (Ensemble annotations, start to end length for build GRCh38.p14) and the mean differential expression scores (log2 fold change multiplied by adjusted p-value) in the SCaBER and VMCUB1 cell lines. Note the strong correlation with gene length for downregulated genes (Pearson $r = -0.38$ for genes with score below 0), whereas only a weak correlation was observed among upregulated genes ($r = -0.091$). B: Density plot showing the distribution of gene lengths among all genes, and among the top 364 (2.5%) up- and down-regulated genes, respectively.*

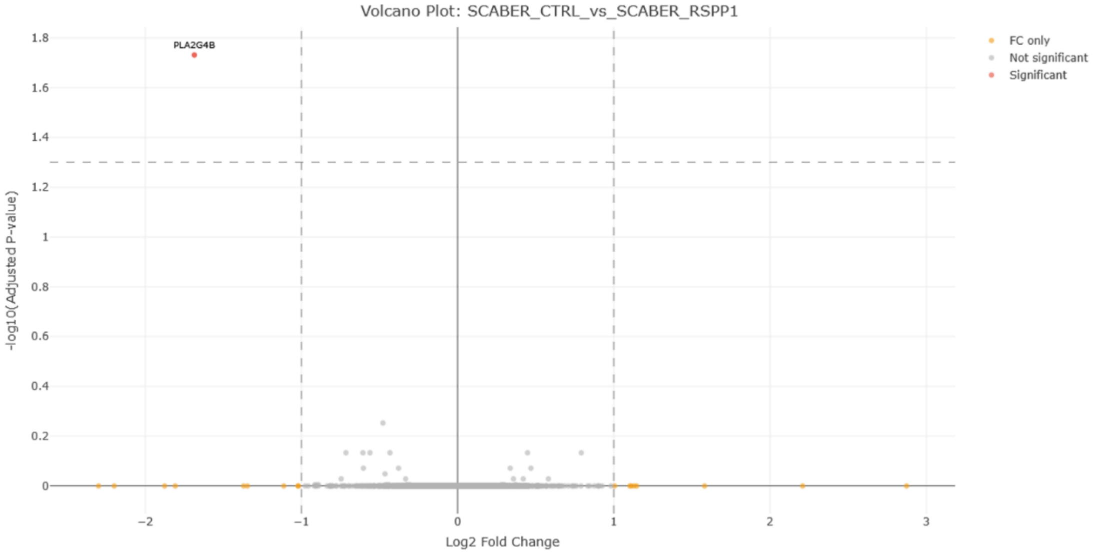


**Figure S18: Exogenous SPP1 protein alone does not alter the transcriptional profile of SCaBER cells.** *Volcano plot plot showing genes significantly upregulated by recombinant SPP1 protein in SCaBER cells.*

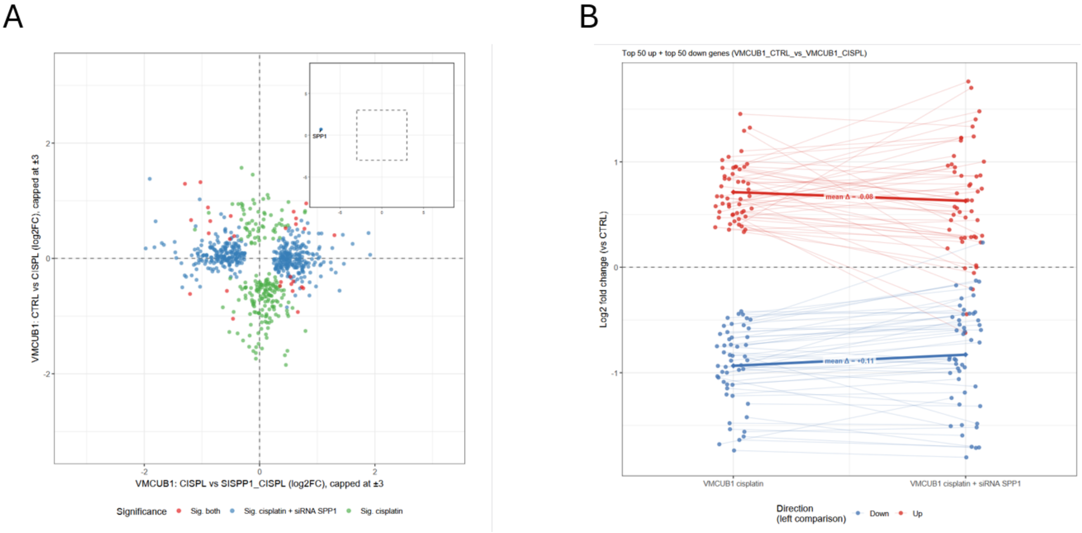


**Figure S19: SPP1 inhibition does not specifically modulate the response of VMCUB1 cells to cisplatin.** *Scatter plots (A) and paired dot plots (B) comparing the transcriptional changes induced by cisplatin treatment in VMCUB1 cells with those observed following the siRNA targeting SPP1 transfection. All significantly modulated genes are shown on the scatter plot and the top 50 upregulated and top 50 downregulated genes are highlight on the paired dot plots.*
